# Using causal mapping to document the perceived relationship between instructor practices and undergraduate student effort in an active-learning science course

**DOI:** 10.64898/2026.12.09.772686

**Authors:** Baylee A. Edwards, Kathryn E. Fenton Hudspeth, Molly Budhiraja, Zahraa M. Kamil, Jusreen Kaur, Sara E. Brownell, Katelyn M. Cooper

## Abstract

**Background:** Undergraduate science instructors committed to teaching in evidence-based ways must consider how they can promote authentic effort among undergraduates at a time when technology makes artificial effort, or inauthentic behavior that mimics genuine participation, increasingly easy and tempting to engage in. Drawing from self-determination theory and the cognitive theory of reciprocal exchange, we identified a set of instructor practices that may increase student authentic effort behaviors, such as seeking help or genuinely engaging in class. We hypothesized that instructor practices would promote effort behaviors by altering students’ perceptions and emotions related to the course.

To assess our hypothesis, we interviewed 55 undergraduates enrolled in a large-enrollment upper-level science course in the United States about how they were impacted by six practices implemented by their instructor (e.g., using student names, incorporating student feedback, creating opportunities for student-instructor interactions). We adapted a mixed-methods causal mapping approach to answer our research questions. This methodological design integrates qualitative and quantitative data through data transformation. We quantified instances of cause-effect pairs extracted from our qualitative interviews and mapped them using frequencies to visualize participants’ causal reasoning. The transformed data in the quantitative map were integrated with qualitative interview data by leveraging the meaning students described in their interviews to define and operationalize students’ perceptions, feelings, and effort behaviors.

**Results:** Students identified that the instructor practices led to four effort behaviors in the course: (a) attention and engagement, (b) trying harder, (c) help-seeking, and (d) attendance. Student perceptions of instructor caring, instructor approachability, and instructor humanness, as well as student feelings of mattering, emerged as potential mediators between the six instructor practices and student effort behaviors.

**Conclusions:** This study provides proof of concept that students perceive instructor practices can promote authentic effort in large undergraduate active learning science courses. Causal mapping showed that instructor practices can change student perceptions and feelings, which have the potential to promote student effort. This work reveals instructor practices that can be implemented to combat artificial effort in active learning science courses and highlights the perceptions and emotions underlying undergraduates’ decisions to genuinely engage in their courses.

## Introduction

In large-enrollment active learning science courses, authentic student effort is essential for self-regulated student learning to occur, yet it is becoming increasingly difficult to prevent students from instead engaging in what we refer to as artificial effort, or inauthentic behavior that mimics genuine participation. The proliferation of generative artificial intelligence (AI) combined with near-universal smart phone access has amplified opportunities for students to outsource cognition, even when engaging in activities that were previously less susceptible to artificial effort, such as in-class polling or group work and free-response questions (J. Freeman, 2025; Pew Research Center, 2025; Reyes & Contractor, 2025; Roy & Jony, 2026; Suazo Galdames et al., 2026). As such, science instructors must reconsider how to motivate students to authentically engage in structured self-regulated learning, particularly in the context of large-enrollment active learning science courses. In this study, we examine student perceptions of the effects of six instructor practices predicted to promote authentic student effort behaviors, defined as behaviors that support self-regulated learning by fostering intrinsic motivation and decreasing barriers to resources. We assess to what extent students report that the instructional practices affected their perceptions and feelings and subsequent motivation to put forth authentic effort in a large-enrollment undergraduate active learning science course.

### Active learning benefits depend on authentic student effort

Active learning teaching approaches have been shown to yield higher grades and better conceptual understanding among undergraduate science students, compared to traditional lecture (S. Freeman et al., 2014; Theobald et al., 2020; Yannier et al., 2021). While definitions of active learning vary among students, instructors, and education researchers (Craig & Hsu, 2025; Doolittle et al., 2023; Driessen et al., 2020), definitions often converge on students learning through structured engagement in activities and discussions in and outside of class to orchestrate distributed practice (Doolittle et al., 2023; Dunlosky et al., 2013; S. Freeman et al., 2014). To facilitate this engagement, instructors design student-centered learning experiences that commonly include preparatory assignments before class, collaborative and problem-solving activities during class, and reinforcement or synthesis activities after class. In-class engagement with content is commonly assessed through personal-response questions (i.e. polling questions or clicker questions) or paper and pencil assessments, which can be done individually by students with subsequent collaborative group work or whole-class discussion. The documented benefits of active learning depend on students authentically engaging in these learning practices. As Cavanaugh and colleagues summarize (2016), engagement in one’s learning involves cognitive, emotional, and behavioral elements (Fredricks et al., 2004) and encompasses students’ self-regulated contributions to the learning process including paying attention, participating in class activities, and actively thinking about course content (M.-T. Wang & Eccles, 2012). Support for these claims comes from studies demonstrating that student effort is central to learning gains in active learning courses (Cavanagh et al., 2016; Eddy & Hogan, 2014). However, the perceived extra-effort and productive struggle associated with engaging in active learning courses is cited by undergraduate science students as a reason that they resist engaging in active learning practices (D. C. Owens et al., 2020).

### Artificial effort threatens the benefits of active learning

Authentic student effort is essential for students to be able to engage in the self-regulated learning that is associated with benefits in active learning courses. If students instead engage in artificial effort, it poses a threat to the efficacy of evidence-based, active learning practices. In its simplest form, artificial effort can arise in situations when a) students have low intrinsic motivation, b) appearing engaged is easier than actual cognitive engagement, and c) there are no immediate consequences for a lack of authentic engagement. For example, when an in-class polling question is graded on participation alone, a student could simply select any answer choice without reading the question and earn the same credit as a student who actively considered the question, discussed it with their peers, and came to the correct answer. Similarly, if students are asked to discuss a scientific concept with their neighbor, they may appear to the instructor as being on task but instead discuss topics unrelated to the course. In both of these cases, it is difficult for an instructor to accurately ascertain student effort based on ambient auditory or visual cues, particularly in the context of larger courses (Fuller et al., 2018; M. T. Owens et al., 2017; Smith et al., 2013). Students may also engage in artificial effort so that they can shift their attention to something else, like checking a notification on their phone. Further, students may choose to make their lack of effort apparent, allowing both themselves and others to attribute failure to not trying rather than to a lack of ability (Cooper et al., 2018; Cooper & Brownell, 2020; Downing et al., 2020). Artificial effort can intersect with academic dishonesty if students engage in outsourced cognition. The proliferation of generative AI has posed wide-spread challenges to the credibility of assessment in higher education (Chan et al., Under review; Leaton Gray et al., 2025), making it easier and faster for students to engage in artificial effort in lieu of self-regulated learning. For example, students may rely on their peers, search engines, or generative AI for their responses to assignments, artificially mimicking personal cognitive engagement and ultimately compromising their learning (Bamasoud et al., 2025; Chan et al., Under review; Ruggieri, 2020; Saber, 2025).

While out-of-class assignments have always been vulnerable to artificial effort since students could copy their peers’ responses or search for answer keys online, in-class active-learning activities have become increasingly susceptible. Due to the common replacement of physical clicker devices with personal electronic devices to facilitate polling questions and gamified learning platforms, instructors are limited in their ability to implement policies against phone and computer use during class because students’ devices are often required to complete in-class activities. Combined with the accessibility of generative AI, this means that students can easily use their devices to type in or snap a picture of a question and have the answer in seconds without their instructor realizing (Palmer, 2026). As such, undergraduates can now apply artificial effort to aspects of in-person active learning courses that were once considered less susceptible to cognitive outsourcing (e.g., polling questions and random-calling on students).

Some argue that instructors can change their assignments to promote self-regulated learning within active learning courses (Kadel et al., 2024; Mollick, 2024; Perkins et al., 2025). Implementing practices such as oral exams, open-ended paper and pencil tests, and in-person group projects can be effective in maintaining academic integrity because students are directly monitored as they demonstrate their learning (Akimov & Malin, 2020; Burke-Smalley, 2014; Chan et al., Under review; Leaton Gray et al., 2025). However, not all of these approaches are feasible in large classes and more concerningly, these approaches largely do not reinstate the distributed practice that has been a hallmark of undergraduate active-learning science courses.

### Promoting authentic effort behaviors in active learning science courses

Given that many distributed practice activities embedded within active learning science courses have become increasingly susceptible to artificial effort, and that alternative assessment structures are often impractical to implement in large-enrollment settings, we argue that fostering student motivation to put authentic effort into their learning is essential. Motivation to learn can impact three aspects of actions including direction (choice), intensity (effort), and duration (persistence) (Locke & Latham, 2004). In the context of active-learning courses, authentic effort behaviors are student actions that reflect motivation to learn and support self-regulated learning processes, and may include strategic resource use, active participation, persistence when challenged, and sustained cognitive engagement. Unlike artificial effort or lack of effort, authentic effort behaviors require students to direct attention, time, or metacognitive resources toward learning.

## Current study and theoretical framing

In this study, we aimed to explore whether a subset of instructor practices has the potential to promote authentic effort behaviors among undergraduates in a large-enrollment active-learning science course. We intentionally use the word ‘promote’ to capture the instructor’s intention to enhance students’ motivation toward and self-reported engagement in effort behaviors. In addition, we sought to explore whether student perceptions of the classroom and instructor, as well as student feelings, mediated relationships between instructor practices and the promotion of effort behaviors.

We recruited students enrolled in a 275-student upper-level undergraduate active learning science course. The instructor of the course implemented six practices with the intent to promote authentic effort behaviors among students in the course: 1) using student names, 2) getting to know the class as a whole, 3) normalizing and fostering student mental health, 4) sharing information about herself in class, 5) collecting and implementing student feedback, and 6) creating opportunities for student-instructor interactions.

### Theoretical framing for how instructor practices may promote student effort behaviors

Motivational theory suggests that instructor practices have the potential to promote effort behaviors by indirectly shaping students’ psychological experiences and subsequent motivation to learn (Locke & Latham, 2004; McCabe, 2003; R. M. Ryan & Deci, 2000, 2017). The instructor of the course, who is an undergraduate biology education researcher, drew from two motivational theories when identifying instructor practices that could promote effort behaviors among undergraduates in active learning courses:

### Self-determination theory (SDT)

Self-determination theory (R. M. Ryan & Deci, 2000, 2017), or SDT, posits that social and instructional contexts affect the extent to which individuals experience autonomy, competence, and relatedness, which in turn influences the quality of their motivation. Within SDT, autonomy refers to the feeling that one is choosing a behavior for themselves, rather than being controlled or compelled by others. Competence refers to the feeling that one can be successful in an activity. Relatedness refers to the feeling that one is socially connected, cared for, and respected. When these three needs are supported within the context of a classroom, SDT implies that students would be more likely to engage with course material in a self-directed and effortful manner.

### Cognitive theory of reciprocal exchange

Over the instructor’s decade of teaching, she observed that students sometimes expressed that they feel compelled to put effort into the course because of the amount of effort that she appeared to put in. Relatedly, prior students have commented on how much the instructor cared and explained that they put forth more effort as a result. One potential explanation for these conceptions could be informed by the cognitive theory of reciprocal exchange, which suggests that when someone feels another has done something positive for them, conscious or unconscious feelings of indebtedness, obligation, and gratitude can motivate prosocial behavior to maintain fairness (McCabe, 2003). Applied to this context, if students perceive an instructor is making an effort to promote their learning, they may feel a sense of duty to put more effort into their learning as well in order to convey gratitude for the instructor’s effort or equalize feelings of indebtedness. There is some evidence to support this theory in the context of academia. Studies have shown that when college students perceive their instructors care, they are more likely to care about the class, and ultimately are more engaged, committed, and willing to work hard (Dachner & Saxton, 2015; A. C. Miller & Mills, 2019; Teven & McCroskey, 1997).

### Guiding framework: Instructor practices motivate student effort behaviors through changes in students’ perceptions and feelings

Taken together, these motivational theories suggest that instructor practices may influence student effort behaviors through changes in students’ course-related perceptions and feelings. For example, students can perceive from an instructor practice that the instructor cares or that the class is inclusive. This can lead to intermediate student feelings such as valuing the course or feeling respected, which could then motivate students to engage in effort behaviors (McCabe, 2003; R. M. Ryan & Deci, 2000, 2017). These theories identify student motivation as the driving force that alters behavior, and they suggest that student motivation may depend on instructor practices that allow students to perceive relatedness with the material and the people around them, feel that they have the autonomy to make a choice about their learning, feel as though they are capable of success, and perceive that the instructor puts in effort on their behalf.

### Review of evidence that the six selected instructor practices could promote effort behaviors

In this upper-level science course, the instructor selected six instructor practices to implement in her course based on these motivational theories and other evidence suggesting they may promote effort behaviors:

#### 1. Using student names

Instructors in large-enrollment courses can ask students to put out name tents, or a piece of cardstock folded in half with their name written on it, to facilitate the use of student names by instructors and teaching staff. This is particularly effective in active learning courses where instructors circulate the class interacting with students (Cooper et al., 2017). Undergraduate biology students in large-enrollment courses report that when an instructor uses their name in class, it can increase their comfort engaging in effort behaviors including talking to the instructor and seeking help from them (Cooper et al., 2017). It also can lead to changes in student feelings, such as feeling more invested in the course (Cooper et al., 2017; J. Miller et al., 2025). Finally, when instructors use students’ names in large-enrollment courses, students may perceive that it signals that the instructor cares (Cooper et al., 2017), which could lead to student effort as a result of reciprocal exchange (McCabe, 2003).

#### 2. Making an effort to know the class as a whole

Multiple strategies have been proposed for undergraduate instructors to be able to get to know something about all students in the course, though most of them, such as having students participate in day-one ice breaker activities (Chlup & Collins, 2010; Holbert, 2015; Kavanagh et al., 2011), have only been studied in small courses. A week-1 get-to-know-you survey or homework assignment that collects information about students, including their identities and interests, can easily be carried out in large-enrollment courses (Tanner, 2011, 2013) and is particularly impactful for students when the instructor shares aggregate data about the class composition with the class, in that it can increase student comfort engaging with effort behaviors, namely approaching the instructor (Edwards et al., 2024). This exercise can also signal that the instructor cares, potentially eliciting reciprocal effort from students (Edwards et al., 2024; McCabe, 2003; A. C. Miller & Mills, 2019; Teven & McCroskey, 1997).

#### 3. Sharing information about oneself in class

Instructors can choose to share information about themselves with students during class in a variety of ways. For instance, instructors commonly give a brief introduction about themselves on the first day of the term, sharing information such as their educational background, hobbies, and research interests to help students become familiar with who they are as educators and as people (Iannarelli et al., 2010; Lane et al., 2021; Meaders et al., 2021). Instructors may also intentionally disclose specific identities that they hold to provide role models for students with similar identities (Busch et al., 2024). Undergraduate science students have reported that when instructors reveal identities, it can increase how connected they feel to the instructor and how comfortable they feel approaching them, and it can normalize the idea that individuals with those identities can succeed in science (Adams et al., 2026; Busch, Bhanderi, Brownell, et al., 2025; Busch, Bhanderi, Cooper, et al., 2025; Busch et al., 2022; Edwards et al., 2025; Mohammed et al., 2024). Additionally, instructors can connect information about themselves to the course content, which has been found to be associated with greater student perceptions of instructor trustworthiness, as well as instructor caring (Schrodt, 2013), which may encourage reciprocity (McCabe, 2003). As such, instructors sharing personal information about themselves during class may lead to student effort behaviors by affecting a) students’ perceived relatedness with the instructor, b) the perceived competence of students who can relate to the information being shared, and c) how much students care about the course (McCabe, 2003; R. M. Ryan & Deci, 2000, 2017).

#### 4. Fostering student mental health

Over half of undergraduates struggle with mental health (Eisenberg et al., 2025; Lipson et al., 2022), which can compromise academic motivation, performance, and intention to persist in college (Eisenberg et al., 2009; Mahdavi et al., 2023; Marken, 2024). Specifically, in active-learning science courses, mental health struggles have been associated with feelings of discomfort in class (Cohen et al., 2019) and lower course grades (England et al., 2017, 2019), and these struggles can thwart effort behaviors including coming to class (Araghi et al., 2023), contributing to small group and whole class discussions (Cooper et al., 2018; Downing et al., 2020; Hood et al., 2021), and seeking help from the instructor (Cooper et al., 2025; Cooper & Brownell, 2020). Undergraduates sometimes assume that instructors will not care about or will dismiss their mental health struggles (Busch et al., 2023). As such, if an instructor makes an effort to foster and normalize student mental health, this may foster feelings of relatedness and competence by helping students feel capable, cared for, and respected by their instructor (R. M. Ryan & Deci, 2000, 2017), as well as reciprocal exchange if students feel a sense of indebtedness to care about the course because they are cared for within it (McCabe, 2003), ultimately leading to effort behaviors. Researchers have explored how instructors can support and foster student mental health (Riba, 2024, 2025) and have proposed multiple best practices, including explicitly describing their openness and commitment to student mental health within their syllabus, considering student mental health when designing their course, such as by spacing out course deadlines and exams, signaling support to students by acknowledging their potential stress or struggles during class, and checking in with students and connecting them to support systems outside of the classroom (Coleman, 2022; Hanover Research, 2022).

#### 5. Collecting and implementing student feedback

Instructors can collect student feedback about their teaching and students’ learning throughout the semester, which can be particularly impactful when they “close the feedback loop” by using student feedback to make immediate changes to their course and telling students that their feedback informed those changes (Powney & Hall, 1998; Sahin & Mentor, 2017; Shah et al., 2017; Watson, 2003). Evidence suggests that this practice may promote effort behaviors by affecting students’ feelings of autonomy over their learning (R. M. Ryan & Deci, 2000, 2017). Specifically, students may feel like they matter (Pychyl et al., 2021) and as if their voices are heard (Blair & Valdez Noel, 2014; Stein et al., 2021) when they are able to provide course feedback. One study demonstrated that students are more motivated to attend class when their instructors are open to receiving feedback or criticism (Brewer & Burgess, 2005).

#### 6. Creating opportunities for student-instructor interactions

Student-instructor interactions can make instructors seem more relatable to students and increase student interest, enjoyment, and belonging in class (Sandstrom, 2023), potentially eliciting effort behaviors, including students initiating future interactions (R. M. Ryan & Deci, 2000, 2017). Positive interactions with the instructor can increase students’ engagement in their learning and willingness to try hard within the instructor’s course (Doan et al., 2025; Harper & Thiry, 2024; Rivera Munoz et al., 2020). Instructors can increase the frequency of instructor-student interactions by greeting undergraduates when they enter the room and initiating small talk with them before class starts (Pychyl et al., 2021; Sandstrom, 2023). During class, particularly active learning classes, students and instructors can ask each other questions, one-on-one, as well as during small group or whole class discussions (Beichner et al., 2007; Tanner, 2013). Outside of the classroom, instructors often hold office hours where students can ask questions about content, as well as engage in broader conversations about non-content topics (Hsu, 2025; Hsu et al., 2022). Further, students and instructors can engage in asynchronous e-communication via email, messages on the course page, or other course platforms set up by the instructor (Cuseo, 2018; Sheer & Fung, 2007).

### Course context and implementation of instructor practices

In this study, we examined what students perceived resulted from these six instructor practices when they were implemented in a large-enrollment, upper-level, active learning physiology course. The course served 275 students and met for three 50-minute periods each week for 16 weeks. Two of these weekly class periods occurred in a large lecture hall with stadium-style seating, and all students attended these sessions at the same time. For the final weekly class period, students met in three smaller sections of ∼90 students, and each section was held in a classroom where students sat at round tables that fit a maximum of 8 students. Students completed outside of class assignments before each class period. During all class periods, students were asked to answer clicker questions and/or complete a physical worksheet, and they were encouraged to brainstorm and collaborate with their peers when doing so. Students received course points to incentivize them to complete outside-of-class assignments and in-class assignments. One instructor taught the entire course and was assisted by a teaching team of four graduate and two undergraduate teaching assistants. The instructor is a white woman who had previously taught this active learning course 9 times.

**Table 1** summarizes specific examples of how the instructor incorporated each practice intended to promote student effort behaviors; a more detailed description of how the instructor incorporated each practice is provided in **Supplemental Materials File 1**.

**Table 1:** Examples of how the course instructor implemented each of the six instructor practices of interest.

| **Instructor practice** | **Practice examples** |
|---|---|
| Using student names | - The instructor had students create name tents on the first day of class. Students were expected to bring their name tent to every class, and the instructor used them to address students by name whenever possible.<br>- The instructor printed out her course roster, and when she answered student questions after class, she marked student names on the roster to help connect names with faces. |
| Getting to know the class as a whole | - During week 1, the instructor asked all students to complete an online get-to-know-you survey about their personal identities, backgrounds, and characteristics.<br>- During week 2, the instructor spent ~3 minutes of class time sharing aggregated results from the online get-to-know-you survey with the class. |
| Sharing information about herself in class | - On the first day of class, the instructor spent ~2 minutes of class sharing a slide of information about her personal identities (e.g., a member of the LGBTQ+ community), hobbies (e.g., hiking), pets (e.g., a picture of her dog), and about the physiology research she conducted during graduate school. |
| Fostering student mental health | - The instructor had students complete a mindfulness or wellness activity of their choice for a course assignment.<br>- The instructor had students write positive self-affirmations ahead of their course exams.<br>- The instructor played calming nature sounds at the beginning of class on the day of their exam. |
| Collecting and implementing student feedback | - The instructor periodically used clicker polls to ask all students about their perceptions of specific course practices.<br>- The instructor asked students to submit any questions they had to a class Google Form, and she posted answers to those questions on the course page so that all students could see her answers and feedback.<br>- The instructor deployed multiple reflection surveys throughout the term.<br>- The instructor intentionally made changes to the course based on student recommendations (e.g., assignment types, deadlines, class activities) and attributed the changes to student feedback. |
| Creating opportunities for student-instructor interactions | - Before class, the instructor arrived 15 minutes early to greet students and initiate small talk about non-content topics.<br>- During class, while students were problem-solving, the instructor walked through the aisles asking students about their thinking and answering their questions.<br>- After class, the instructor stayed to answer questions until all students left the classroom.<br>- The instructor encouraged students to attend office hours, and she offered a small amount of extra credit for attending up to three times.<br>- The instructor sent personalized emails to students at multiple points in the semester, including students who were performing well and students who seemed to be struggling. |

## Methods

This study was reviewed and approved by the Arizona State University Institutional Review Board (protocol #00022031).

### Research team positionality

We acknowledge that researchers’ identities, backgrounds, and lived experiences influence their work throughout all stages of the research process (Bourke, 2014; Holmes, 2020). We are an all-woman research team, some of us identify as members of the LGBTQ+ community, some of us struggle with mental health, and we each identify as white, South Asian, or Arab/Middle Eastern. These identities informed the way each of us conceptualized how students might be influenced by the instructor practices we examined in this study. We are also diverse with regard to our university positions and involvement in the course in which this study was conducted. Our team includes biology undergraduate students, graduate students, and professors, as well as research volunteers. Specifically, the research team includes individuals who have taught the course of study, who have been teaching assistants for the course, and who have been entirely uninvolved with the course. Importantly, the researcher who conducted all interviews for this study was not involved with the course. We intentionally included individuals who had varying levels of experience with the course in every other aspect of the research process to help counteract our biases and ensure we were as accurate as possible in our reporting of what occurred within the class and our analysis of student perspectives. All researchers have been involved in one or more active learning courses as a student, a teaching assistant, and/or an instructor, which shaped our initial predictions regarding how instructors might be able to reduce artificial effort and promote effort behaviors among students in these contexts.

### Recruitment

We invited every student enrolled in the large-enrollment upper-level physiology course (N = 275) to participate in our study by emailing them requesting that they take part in a research interview about their course experiences. The recruitment materials emphasized that the course instructor would never know the identity of the students who participated in the interview study, that all interviews would be conducted by a researcher who was external to the class, and that their responses to interview questions would not affect their grade in any way. Students were offered a small amount of extra credit in exchange for their participation in an interview, and multiple extra-credit opportunities were available to students throughout the term. To reduce potential bias based on who signed up for an interview first, we did not limit the number of interview participants from the course, and students were randomly assigned to participate in one of two interview studies about their course experiences when they signed up; students did not know that two different, unrelated studies were being conducted at once, and they did not choose which protocol they were assigned. In total, over half of the class consented to participate in a research interview, and 55 students (20% of the class) were randomly assigned to this protocol and participated in an interview for the present study.

### Cause-effect interviews

We designed an interview script to elicit how, if at all, students perceived the six instructor practices of interest affected their course experiences. First, we asked students whether anything felt different about this particular course compared to the other large courses they had taken so far in college, and if they noted any differences, they were prompted to describe those differences and their impacts. We then asked participants specifically about their perceptions of each of the six practices. Prior to asking about each practice, students were provided a brief summary of what the instructor did related to the practice. For example, for using student names, we prefaced our interview questions with the following information: “[Instructor Name] tries to use student names when talking to you all. She’s done this in a couple of different ways, such as by using the [course roster] when talking to students before and after class and using the name tents during class.” For each practice, we then asked students whether they felt the practice had a positive, negative, or neutral impact on their experiences in the course overall. Based on their responses, students were asked follow-up questions prompting them to explain why they thought the practice had a positive, neutral, or negative impact on their experiences and how, if at all, they specifically felt they were impacted. We intentionally probed the effect of each practice with open-ended questions to avoid biasing student responses (Kallio et al., 2016; Patton, 2014). Specifically, we avoided asking directly about effort behaviors to assess whether they emerged naturally from the interviews.

We hypothesized that the six instructor practices may motivate students to engage in effort behaviors by first evoking intermediate perceptions and feelings. Drawing from SDT (R. M. Ryan & Deci, 2000, 2017) and the cognitive theory of reciprocal exchange (McCabe, 2003), we predicted that the practices would likely evoke perceptions and feelings associated with relatedness and reciprocal caring. As such, after we probed each practice, we asked a series of questions to further examine the potential link between instructor practices and these precursors to motivation. We aimed to assess student **relatedness**, or the feeling that one is socially connected, cared for, and respected, in two ways. First, by explaining that “science classrooms are often considered to be objective, chilly spaces; in other words, people have said that they can feel isolating, overly competitive, and can encourage people to leave their emotions and identities at the door, rather than bringing their full selves into those spaces.” We asked, “Does [this course] feel like that to you? Why or why not?”. These descriptors of science classrooms from the literature (e.g., competitive, isolating, “chilly” (Hall & Sandler, 1982; Parson & Ozaki, 2017; Seymour & Hewitt, 1997; Seymour & Hunter, 2019; Tatapudy et al., 2025)) indicate that science courses may often lack the social connectedness, care, and respect that is required for students to perceive a sense of relatedness. As such, this question aimed to elicit a) the unique aspects of the course that students thought promoted a sense of relatedness, and b) any aspects of the course that resulted in a lack of relatedness and might de-motivate students. Next, we examined participant perceptions of relatedness with regards to the instructor by asking students about what, if anything, made the instructor seem more human, with follow up questions about whether and how the instructor seeming human impacted them. In prior studies, students have described their large college science courses as impersonal, and research on scientist stereotypes suggests scientists are often thought of as cold and socially disconnected (Cash et al., 2017; Gligorić et al., 2024; Gormally & Inghram, 2021). Additionally, during pilot interviews (discussed below), students specifically referred to many of their science instructors as “robotic” and “inhuman,” further indicating a lack of connectedness and ultimately relatedness. Thus, we aimed to assess whether certain instructor practices might help promote student perceptions of relatedness with their science instructors by making them seem more human. Finally, we probed **reciprocal caring** by asking students whether they felt the instructor cares, and if they indicated that they did perceive she cares, we asked them to explain what they thought she cares about, how they could tell she cares about those things, and how, if at all, her caring impacted them and their course experiences.

Given the semi-structured nature of our interviews, the interviewer asked follow-up questions to further examine student ideas based on their responses to the questions in our protocol. Anytime students referenced a feeling, perception, or effort behavior, the interviewer aimed to identify the cause. Further, the interviewer probed if there were any downstream feelings, perceptions or effort behaviors that resulted from what each student discussed.

To assess the clarity and face validity of the interview script, one researcher conducted six pilot interviews prior to conducting the interviews included in this study (Castillo-Montoya, 2016; Kallio et al., 2016). We used these pilot interviews to test whether our interview questions were eliciting appropriate responses and specifically sampled students who had previously taken the same course with the same instructor. We revised the interview protocol after each interview to improve the clarity, sequencing, and quality of our questions until no additional changes were needed (Shoozan & Mohamad, 2024). The final version of the protocol can be found in **Supplemental Materials File 2**.

Interviews averaged 53 minutes and were conducted via Zoom by a single researcher (B.A.E.) over a 2.5-week data collection period at the end of the spring 2025 term. All interviews were de-identified and professionally transcribed prior to analysis.

### Post-interview survey

Immediately after their interview, students were asked to complete a brief survey collecting demographics such as their gender, race/ethnicity, year in college, and age. A copy of the post-interview survey questions that we analyzed for this study can be found in Supplemental Materials File 3.

### Analysis: Causal mapping

The goal of the analysis was to assess whether students perceive that these six instructor practices promoted effort behaviors and, if so, document mechanisms as to how an instructor practice may lead to student behavioral changes. To do so, we adapted qualitative causal mapping approaches (Axelrod, 1976; Bryson et al., 2004; Powell et al., 2024) to document the mechanistic relationships between our independent variables (the six instructor practices) and dependent variables (student effort behaviors) of interest.

Our approach to causal mapping integrates qualitative and quantitative data through data transformation (Fetters et al., 2013). Specifically, we quantify instances of cause-effect pairs extracted from our qualitative interviews and map them using frequencies to visualize participants’ causal reasoning. The transformed data in the quantitative map are integrated with the qualitative interview data by leveraging the meaning described in the qualitative interviews to define and operationalize students’ perceptions, feelings, and effort behaviors.

Causal mapping approaches (Axelrod, 1976; Bryson et al., 2004; Powell et al., 2024) differ from other more common methods of quantitative and qualitative data analysis. Most quantitative analyses either can only probe correlations between variables, rather than examining causation, or can only examine causal relationships present among a small number of predetermined variables; in contrast, causal mapping allows researchers to investigate participant-perceived causality among many different variables, including those that emerge organically and had not been considered prior to data collection. Causal mapping also differs from many traditional methods of qualitative analysis (Braun & Clarke, 2006; Clarke & Braun, 2017; Saldana & Omasta, 2016) by allowing researchers to code for causal relationships described by participants instead of coding for themes in isolation. Researchers can then visualize those relationships in a cause-effect map to display the aggregate pathways of causes and effects described across the sample. Extending beyond typical applications of causal mapping, we drew from motivational theories (McCabe, 2003; R. M. Ryan & Deci, 2000, 2017) to organize variables into tiers (instructor practices, student perceptions, student feelings, and student effort behaviors), allowing for better interpretability and clearer visualization about whether and how a series of independent, dependent, and mediating variables causally relate to one another. Causal mapping is based on students’ subjective perceptions of connectedness, which we consider to be a strength of this approach for our specific research questions.

#### Cause-effect open coding

Below, we outline the components of cause-effect open-coding, which aims to describe the relationship between independent and dependent variables, accounting for mediating variables. Two researchers (B.A.E. and S.E.B.) reviewed half of all interview transcripts (n=27) together, taking detailed analytic notes (Birks et al., 2008) as they proceeded through the following steps.

**Step 1. Assigning primary independent and dependent variables.** Researchers began by confirming the six instructor practices as the independent variables of interest. The outcomes of interest, or dependent variables, were students’ enhanced motivation to engage in and student-perceived increased engagement in effort behaviors.

**Step 2. Inductively identifying variables and cause-effect language.** Next, the researchers sought to identify (A) specific instances of effort behaviors, (B) potential mediating variables, and (C) cause-effect language. During this initial review, coders considered four analytic rules: (1) Effort behaviors were defined as behaviors that often reflect intrinsic motivation (e.g., a student wants to try their best) and decrease barriers to resources (e.g., a student seeks help from their instructor), supporting self-regulated learning. An effort behavior included a) when a student indicated that they were motivated to engage in one such behavior, or b) when a student indicated that they actually engaged in that behavior. (2) Potential mediating variables were defined as student feelings and perceptions that participants reported as resulting from the instructor practices. Perceptions were defined as cognitive interpretations or judgments about the instructor or the classroom, while feelings were defined as subjective emotional or affective responses. (3) Cause-effect relationships were defined as instances where students indicated that one variable led to or influenced a second variable. Together the researchers developed and refined an initial codebook considering the aforementioned rules. (4) Codes were only assigned if a participant described a cause-effect relationship within their responses. To count as a cause-effect relationship, a participant needed to explicitly state that one variable (e.g., instructor practices) led to or influenced another variable (e.g., a feeling) within the context of the course.

**Step 3. Investigator triangulation and refinement of the variable codebook and cause-effect language.** Four additional researchers, including three undergraduates who had taken active-learning courses but not this course, as well as a prior teaching assistant for this course with expertise about the class (M.B., Z.K., J.K., and K.F.H.), engaged in investigator triangulation. They read through the codebook and independently reviewed a new set of four interviews to challenge assumptions made by the initial coders, identify overlooked themes, and strengthen the credibility and trustworthiness of the codebook (Patton, 1999). After the team coded each of the interviews, the four researchers met with the initial coders, and together, the six researchers refined the codebook. No new independent or dependent variables emerged. Additional mediating variables were added based on the review, and multiple definitions were adjusted for specificity and clarity. A final copy of the codebook can be found in **Supplemental Materials File 4**.

**Step 4. Coding data to consensus.** Four researchers (M.B., K.F.H., Z.K., and J.K.) worked in rotating pairs to code all 55 interviews to consensus (Pfeifer & Dolan, 2023). Team members coded the interviews in rounds, with four interviews in every round. Within each round, two researchers independently coded their four transcripts for cause-effect relationships between instructor practices, perceptions, feelings, and effort behaviors. The pair then came together to discuss and resolve any discrepancies in their coding. After each round of coding, the pairs rotated so that every coder on the team coded to consensus with each other team member for at least one round within the coding process, enhancing the credibility and trustworthiness of the analysis.

#### Cause-effect mapping of relationships

After cause-effect open coding was complete, all coded cause-effect pairs were organized into a long-format dataset, with each row representing a single student-described cause-effect pair and with columns containing the participant identifier, coded cause, and coded effect. Some students described the same cause-effect pairs multiple times within their interview; to avoid artificial inflation of sentiments repeated by the same student, duplicate cause-effect pairs mentioned by the same student were removed. Any cause-effect pairs that were not mentioned by at least three unique students (∼5% of the sample) were removed as well to allow us to focus on cause-effect relationships independently identified by multiple students (Guest & MacQueen, 2008).

We designed a project-specific workflow using a Python program with support from pre-existing libraries (NetworkX (Hagberg et al., 2008) and PyVis (Perrone et al., 2020)) to create a tiered causal network. Within the network, each node represented a particular code that was assigned during the cause-effect open coding process. The nodes were grouped into tiers based on thematic categories: instructor practices (tier 1), student perceptions (tier 2), student feelings (tier 3), and student effort behaviors (tier 4). Tiers were ordered to reflect our hypothesized progression based on our theoretical frameworks, from independent variables (tier 1) to potential mediating variables (tiers 2 and 3), to dependent variables (tier 4). We chose to separate the mediating variables into two tiers so that we could better visualize the relationships between mediating feelings and mediating perceptions. Literature suggests that perceptions would be most likely to lead to feelings, which guided our decision to include perceptions in tier 2 and feelings in tier 3 (Pekrun, 2006; Pekrun et al., 2007); however, the model was developed in such a way that we captured both perceptions that led to feelings and feelings that led to perceptions. The nodes within each tier were grouped by the researchers based on similar themes that arose from the inductive coding of the interviews.

Connections between nodes were included to represent the causal relationships that students described between ideas, and we restricted the direction of connections included in the network based on our research questions. Connections originating from variables in tier 1 (independent variables) were restricted to point towards mediating variables (tiers 2 and 3) and dependent variables (tier 4). Connections stemming from tiers 2 and 3 were restricted to point towards other mediating variables (tiers 2 and 3) and to dependent variables (tier 4); for example, connections stemming from a feeling in tier 3 could point to either a perception in tier 2, another feeling in tier 3, or an effort behavior in tier 4 but could not point towards an instructor practice in tier 1 since instructor practices served as our independent variables. Finally, connections originating in tier 4 were not present in our data but also would not be permitted because effort behaviors served as the dependent variable of interest in our research question.

### Interpreting the cause-effect network and pathway maps

Within the cause-effect network, nodes are represented by circles and connections are represented by arrows that point from the cause node toward the effect node. Arrows only appear if a minimum of three unique students described a specific cause-effect pair, and arrow thickness represents the number of students who mentioned each cause-effect pair. We encourage readers to exercise caution when drawing conclusions about the relative salience of causal relationships based on arrow thickness; because we directly probed certain student perceptions within our interview protocol (i.e., student perceptions that the instructor cares, that the instructor seems human, that the course is warm, and that the course is inclusive), the thickness of connections involving these deductively-derived nodes should not be compared to the thickness of connections involving nodes that emerged inductively.

To facilitate interpretation, we applied colors to the arrows present within the cause-effect network to create pathway maps (**Figure 1** illustrates a simplified pathway map). Pathway maps visualize the three types of effects each instructor practice had on students: direct effects, indirect effects, and partial effects. We conceptualized each of these effect types based on our independent and dependent variables. **Direct effects** (depicted by red arrows) represent participant statements that directly link an instructor practice (independent variable) to an effort behavior (dependent variable). They appear on our pathway maps as a single arrow from an instructor practice in tier 1 to an effort behavior in tier 4. **Indirect effects** (depicted by blue arrows) represent cases when: (a) participants described that an instructor practice (independent variable) led to a perception or feeling (mediating variable), and (b) the same or different participants described that the perception or feeling (mediating variable) led to an effort behavior (dependent variable). Indirect effects appear as multi-step pathways that begin with an instructor practice in tier 1, move through tiers 2 and/or 3, and then end with an effort behavior in tier 4. **Partial effects** (depicted by black arrows) represent cases when an instructor practice (independent variable) led to a perception or feeling (mediating variable), or when one perception or feeling (mediating variable) led to a different perception or feeling (mediating variable), but those perceptions or feelings did not ultimately lead to an effort behavior. Partial effects can appear as a single arrow or a multi-step pathway, but they never form a complete pathway from tier 1 to tier 4. Notably, indirect effects and multi-step partial effects are formed by combining cause-effect relationships described across participants, which means they can consist of relationships described by different participants and do not necessarily reflect the same participants’ chain of causal reasoning.

**Figure 1:**
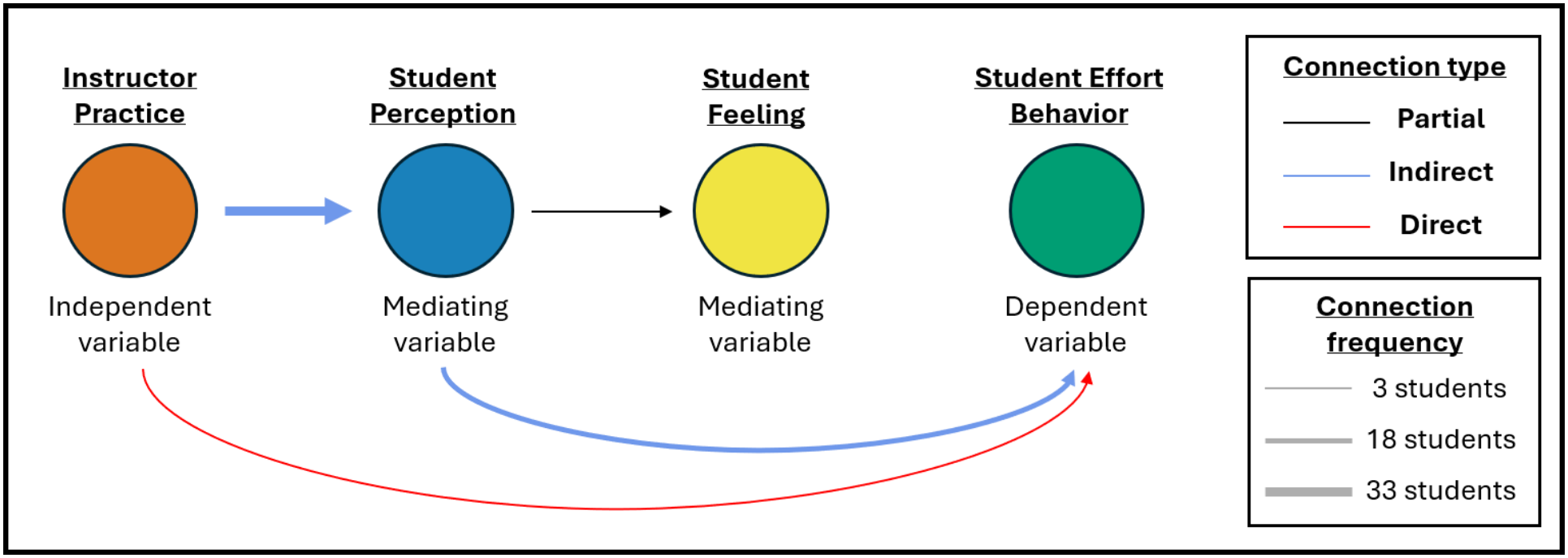
Simplified cause-effect map demonstrating cause-effect relationships between independent variables (instructor practices), mediating variables (student perceptions and feelings), and dependent variables (student effort behaviors). Arrow thickness corresponds with the number of students who mentioned each cause-effect pair, and the connection frequency key displays examples of how thick connections with certain frequencies appear to provide anchors for comparison. The example direct effect is depicted by a red arrow and displays a relationship where a student indicated that an independent variable led to a dependent variable. The example indirect effect is depicted by a blue arrow and displays a relationship where a student indicated that an independent variable led to a mediating variable, and either the same or a different student indicated that the mediating variable then led to a dependent variable. The example partial effect is depicted by a black arrow and displays a relationship where a student indicated that one mediating variable that resulted from the independent variable led to another mediating variable.

## Results

Participant demographics are summarized in **Table 2**. Most participants were women (70.9%) and were in their third year of college (54.5%). The mean age of our sample was approximately 21 years old. Participants held a variety of racial/ethnic identities, with most students identifying as white (32.7%), Hispanic/Latinx (27.3%), or Asian (21.8%).

**Table 2:** Participant demographics.

| **Identity** | **% (n) of participants (n = 55)** |
|---|---|
| **Gender** |  |
| Woman | 70.9% (39) |
| Man | 25.5% (14) |
| Gender non-binary | 3.6% (2) |
| **Race/ethnicity** |  |
| White | 32.7% (18) |
| Hispanic/Latinx | 27.3% (15) |
| Asian | 21.8% (12) |
| Middle Eastern | 12.7% (7) |
| Native American | 2.6% (2) |
| Black | 1.8% (1) |
| **Year in college** |  |
| First year | 1.8% (1) |
| Second year | 20.0% (11) |
| Third year | 54.5% (30) |
| Fourth year | 14.5% (8) |
| Fifth year or higher | 7.3% (4) |
| **Mean age:** | 21.2 years old |

### Cause-effect relationships between instructor practices and student effort behaviors

Most commonly, interviews yielded that the six instructor practices resulted in positive student perceptions about the instructor or the course, which students described led to positive feelings related to the course and promoted their effort behaviors (**Figure 2**). All 55 interview participants are represented in the network model, and each student described at least 13 of the causal relationships present in the network. Within the network, the maximum number of causal relationships described by any individual student was 49, and the mean and median number of relationships described per student were 28 and 29, respectively.

**Figure 2:**
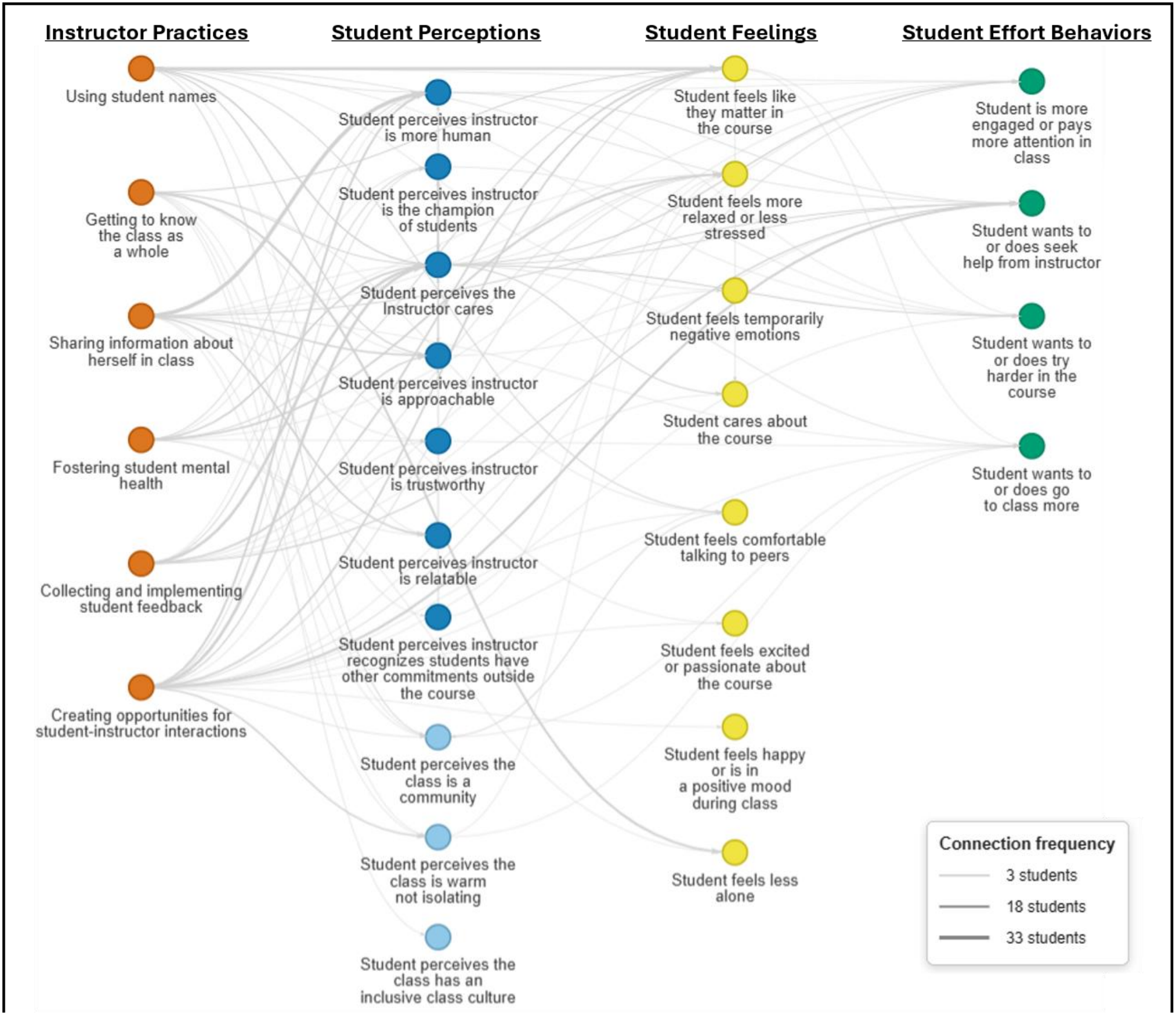
Complete network, representing 55 participant interviews and displaying the cause-effect relationships that students reported occurred between instructor practices and potential effort behaviors, commonly mediated by student perceptions and feelings. Each gray arrow represents a cause-effect relationship described by at least three students during their interviews, with all arrows pointing from the described cause to the described effect. Arrow thickness corresponds with the number of students who mentioned each cause-effect pair, and the connection frequency key displays examples of how thick connections with certain frequencies appear to provide anchors for comparison. Orange nodes in the first column (tier 1) represent instructor practices. Blue nodes in the second column (tier 2) represent student perceptions, with dark blue representing their perceptions of the instructor and light blue representing their perceptions of the course environment. Yellow nodes in the third column (tier 3) represent student feelings. Green nodes in the fourth column (tier 4) represent student effort behaviors.

In **Part 1**, we present the network model holistically, describing the mediating student perceptions and feelings that emerged from the data, as well as the specific effort behaviors students described. In **Part 2**, we examine each instructor practice and their direct effects, indirect effects, and partial effects on mediating and outcome variables, and we present pathway maps that visualize those effects. In **Supplemental Materials File 5 and File 6**, we present quotes that reflect each node and connection described in Part 1 and Part 2.

### Part 1: Students report that instructor practices promoted effort behaviors, often by affecting their feelings and perceptions about the instructor and course

In Part I, we describe the perceptions, feelings, and effort behaviors that emerged from student interviews as resulting from the six instructor practices.

### Perceptions

Students described an array of perceptions of the instructor and the course that they attributed to instructor practices; all perceptions are depicted in **Figure 2** as blue circles and are defined with example quotes in **Supplemental Materials File 5, Table S1**. Many of these perceptions were specifically about the course instructor, illustrated by dark blue circles. For example, most students discussed perceiving that the instructor <u>cared</u>, describing that the instructor cared about students, their wellbeing, their learning, and the course overall. Further, many also explained that the instructor seemed <u>human</u>. These perceptions were likely prevalent because we asked students about them directly in our interview protocol. However, students held other perceptions about the instructor that emerged inductively. For instance, some students described perceiving that the instructor was <u>a champion of students</u>, explaining that it seemed she had students’ best interests in mind and designed the course to promote their success. Additionally, some discussed that the instructor seemed to <u>recognize that students had other commitments and obligations outside of the course</u>, and her course structure and expectations reflected that understanding. Participants also described the instructor as <u>approachable</u> (e.g., the student perceived the instructor was not intimidating to talk to), <u>relatable</u> (e.g., the student perceived they had something in common with the instructor), and <u>trustworthy</u> (e.g., the student perceived they could trust the instructor with their learning).

Students also highlighted perceptions that they held about the course environment resulting, either directly or indirectly, from instructor practices (light blue circles). When we probed about whether they perceived the classroom environment was “chilly,” many students described the class as the opposite, explaining that they thought it was <u>warm</u>, and instead of having to leave their identities at the door, they perceived that the class had an <u>inclusive culture</u> that allowed them to be completely themselves. Additionally, we inductively identified that students perceived a strong sense of <u>community within the course</u>, explaining that the class operated as a team that was working jointly towards the same goal.

### Feelings

Students also discussed an array of feelings that they experienced related to the course as a result of an instructor practice; all feelings are depicted in **Figure 2** as yellow circles and are defined with example quotes in **Supplemental Materials File 5 Table S2**. Most commonly, students described that they felt <u>they mattered</u> in the course, explaining that they felt seen, heard, and like they were more than just a number in the class. Additionally, students cited feeling <u>less alone</u> in their goals, identities, struggles, and life experiences, and they explained that they felt <u>more comfortable talking to their peers</u> and engaging in peer discussion during class. Students also described that they noticed they were in a <u>happy or positive mood during class</u>, even if they were feeling negatively before. Further, students explained that they <u>cared about the course</u> and their performance within it, and they felt <u>excited or passionate</u> about what they were learning. Many participants also indicated that they felt <u>more relaxed or less stressed</u> about the course, either compared to how they felt previously or how they typically feel in their other courses. While some students discussed feeling <u>negative emotions</u> in the course, such as frustration, discomfort, or uncertainty, they typically explained that those emotions were temporary and resolved as they became more familiar with the class.

### Effort behaviors

Students reported that the six instructor practices of interest ultimately resulted in, or motivated, four effort behaviors related to the class; all effort behaviors are depicted in **Figure 2** as green circles and are defined with example quotes in **Supplemental Materials File 5 Table S3**. Participants commonly indicated that they were <u>more engaged and paid more attention</u> during class, explaining that they were more inclined to participate, listen, and focus. Students also described that they were more likely to <u>seek help from the instructor</u> by asking her questions or reaching out when they were struggling, and they were <u>motivated to try</u> in the course, explaining that they wanted to try their best and do as much and as well as they could. Finally, students indicated that they <u>attended class more</u> because of certain practices, perceptions, and feelings, explaining that they wanted to be present in the course and recognized it was important for them to show up.

### Part 2: Specific impact of instructor practices

Students reported that five of the six instructor practices we investigated directly affected at least one of their effort behaviors, and by examining the causal relationships students identified in aggregate, we found that the six practices could indirectly lead to all four effort behaviors. Tables providing an example quote for each student-described cause-effect pair can be found in **Supplemental Materials File 6**. Below, we report on each practice and how students perceived they were impacted by them, including the pathways through which each practice influenced student effort behaviors.

#### Using student names

The course instructor used student names whenever possible throughout the semester, primarily by having students create name tents to place in front of them during class.

##### Direct effects

Students described that the instructor using student names directly impacted three of their own effort behaviors: the practice promoted greater engagement and attention during class, made students more willing to seek help from the instructor, and made them want to try harder in the course (**Figure 3**, red arrows).

**Figure 3:**
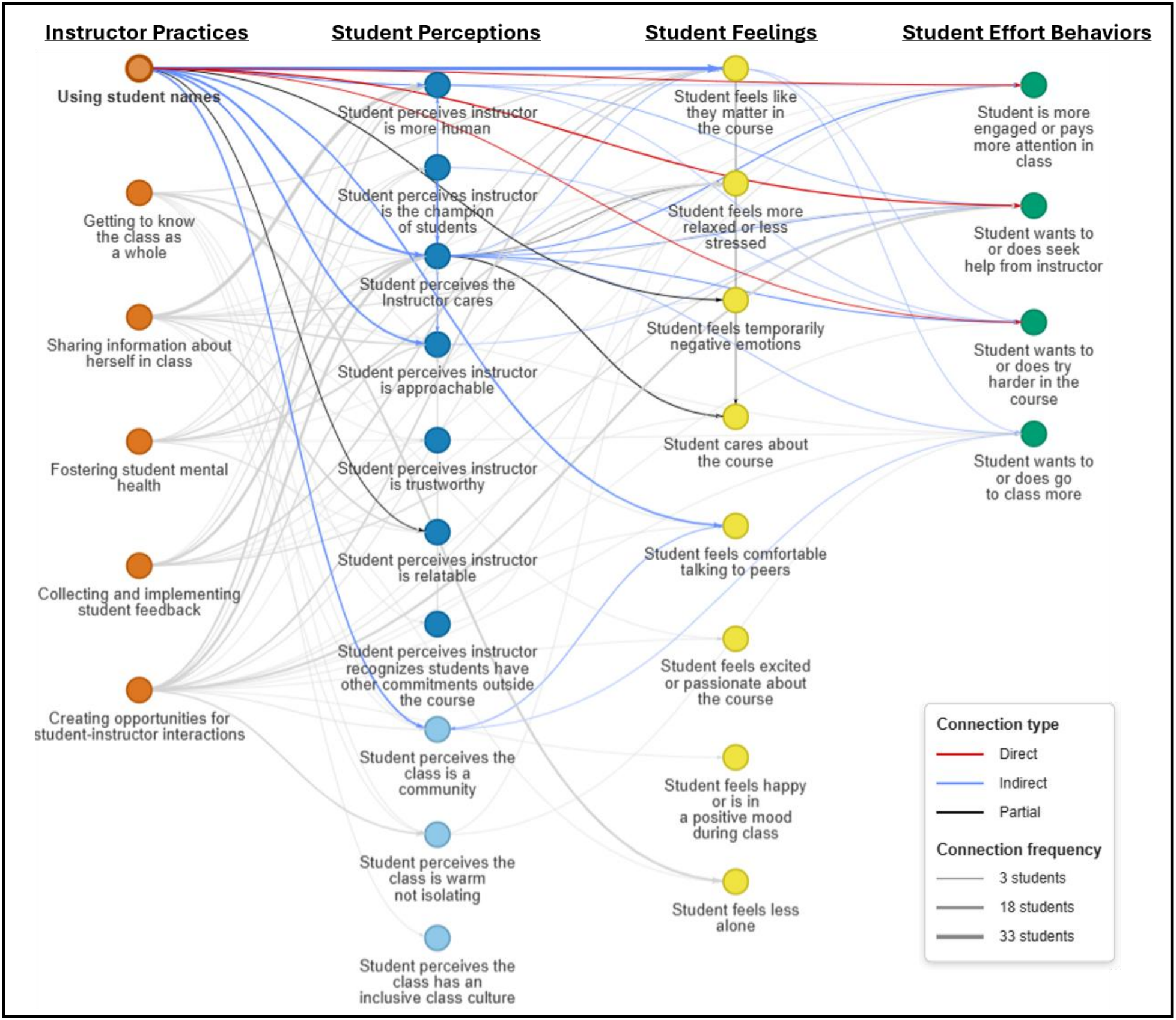
*Using student names pathway map* displaying the cause-effect relationships that students said occurred between the instructor using student names and students’ own perceptions, feelings, and effort behaviors. Each arrow represents a cause-effect relationship explicitly described by at least three students during their interviews, and arrow thickness corresponds with the number of students who mentioned each cause-effect pair. The connection frequency key displays examples of how thick connections with certain frequencies appear to provide anchors for comparison. Red arrows reflect direct effects, blue arrows reflect indirect effects, and black arrows reflect partial effects. Gray arrows reflect cause-effect relationships that were present for other instructor practices unrelated to the use of student names.

##### Indirect effects

Based on student insights, the instructor using student names also indirectly led to all four effort behaviors (**Figure 3**, blue arrows); the practice directly impacted participants’ perceptions and feelings related to the course, which then motivated their effort behaviors. In one of the most prevalent pathways for this practice, the instructor using student names made many students feel like they mattered within the course (they felt important because the instructor wanted to know who they were and address them personally), which then helped them to be more engaged and attentive during class and made them want to go to class more.

Additionally, participants explained that the instructor’s use of student names influenced their perceptions of her. For example, some said that the practice made her seem more human, which then made them more willing to seek help from her, increased their engagement and attention during class, or made them try harder in the course. Students also explained that the practice made the instructor seem more approachable, which increased their help-seeking behaviors. Further, both the practice and the instructor’s approachability were associated with the perception that she cared, which led to all four of the effort behaviors. Additionally, some explained that seeing how much the instructor cared made her seem even more approachable and human and increased their feelings of mattering, further reinforcing the effort behaviors that resulted from those mediating variables. The instructor caring also made her seem like a champion of students, which then reinforced student caring perceptions and made students want to try harder in her class.

The instructor’s use of names also influenced students’ perceptions of the course. It led to them perceiving that the class was a community, which then made them want to come to class more. Some of the particular name-related practices that the instructor incorporated, such as having everyone create and use name tents, also made them feel more comfortable talking to their peers during class because those visual displays allowed students to more easily address each other by name; this increased comfort then strengthened the sense of community students perceived within the course, reinforcing the indirect impact of name use on student attendance.

##### Partial effects

In addition to these direct and indirect effects on their effort behaviors, students also described partial effects where the practice led to an intermediate variable (**Figure 3**, black arrows). For example, participants explained that the instructor’s use of student names made her seem more relatable. Further, students explained that they cared more about the course because of their perception that the instructor cared and their feelings of mattering, both of which resulted from the instructor’s use of student names. Students also indicated that they felt more relaxed and less stressed in the course because the instructor cared. Finally, some students explained that they felt initial negative emotions, such as discomfort or alarm, when the instructor used their name because they were used to feeling anonymous in their large courses; notably, they did not mention downstream negative effects of those emotions and instead explained that the emotions lessened over time as they got used to the practice and recognized its benefits.

#### Getting to know the class as a whole

To get to know the class as a whole, the instructor asked all students to complete an online get-to-know-you survey during the first week of class, and the following week, she shared a brief summary of aggregated results from that survey during class to help students better understand who their peers were.

##### Direct effects

Students did not report any direct effects of the instructor getting to know the class as a whole on their effort behaviors (**Figure 4**).

**Figure 4:**
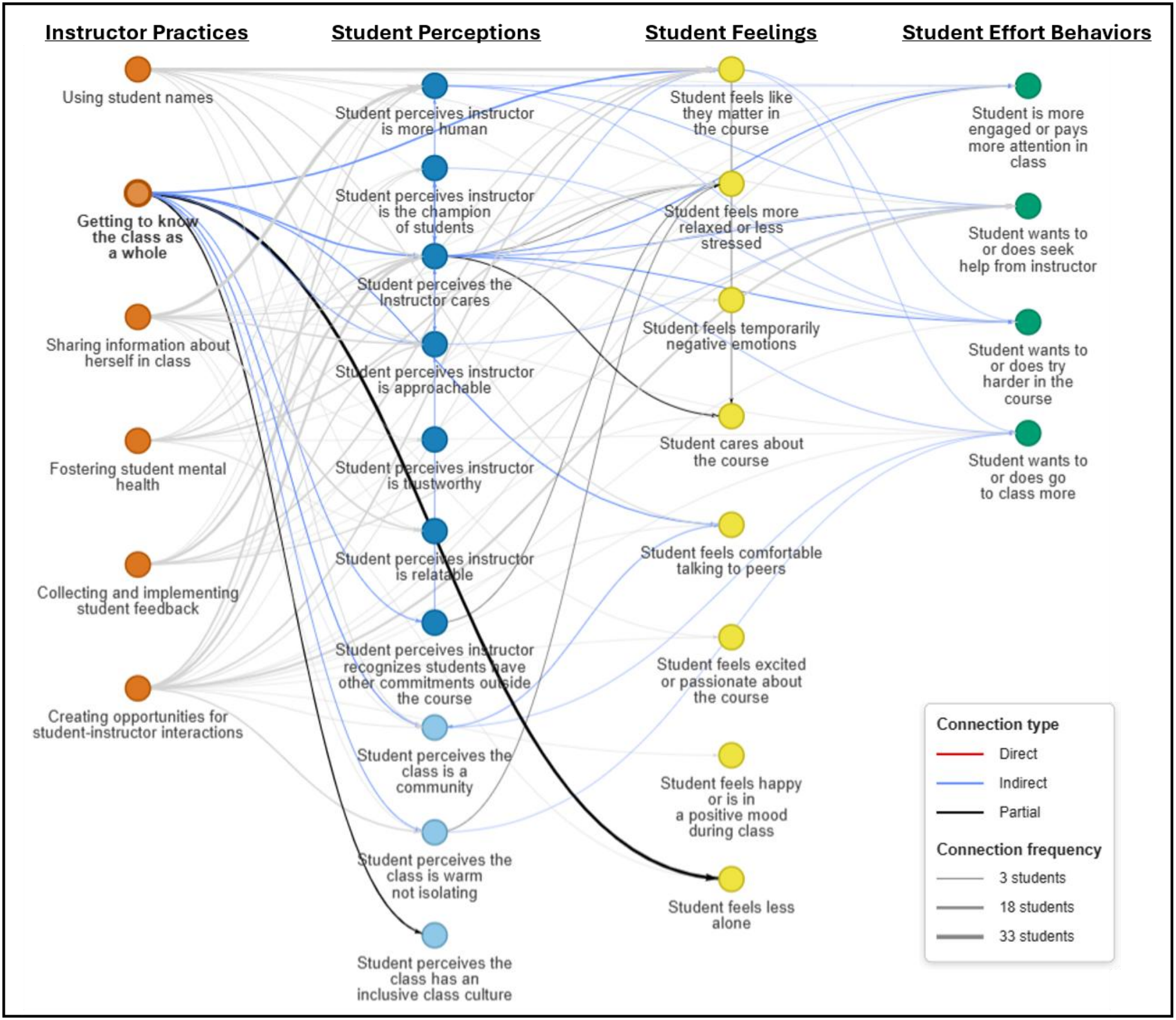
*Getting to know the class pathway map* displaying the cause-effect relationships that students said occurred between the instructor getting to know the class as a whole and students’ own perceptions, feelings, and effort behaviors. Each arrow represents a cause-effect relationship explicitly described by at least three students during their interviews, and arrow thickness corresponds with the number of students who mentioned each cause-effect pair. The connection frequency key displays examples of how thick connections with certain frequencies appear to provide anchors for comparison. Red arrows reflect direct effects, blue arrows reflect indirect effects, and black arrows reflect partial effects. Gray arrows reflect cause-effect relationships that were present for other instructor practices unrelated to getting to know the class as a whole.

##### Indirect effects

Despite a lack of direct effects on student effort behaviors, we found multiple pathways through which the instructor’s attempts at getting to know the whole class indirectly promoted student effort behaviors (**Figure 4**, blue arrows). Regarding perceptions of the instructor, we found that students thought this practice showed that the instructor cared, which then led to all four effort behaviors. Further, students explained that seeing how much the instructor cared made her seem more human and more like a champion of students, which increased student help-seeking, increased student engagement, and/or made students want to try harder in the course. Additionally, participants indicated that the instructor’s attempts at getting to know the class showed them that the instructor was aware they had other commitments outside of the course. Trying to get to know the class, her awareness about student commitments, and her caring each made the instructor seem more approachable, which increased students’ willingness to seek help from her. Further, the instructor’s awareness about student commitments, her approachability, and the perception that she was a champion of students each reinforced student perceptions of instructor caring. Students also perceived that the instructor’s attempts at getting to know the class improved their perceptions of the course by making it seem warm and by creating a strong sense of community, both of which then made students want to attend class more. Undergraduates explained that the practice helped them feel more comfortable talking to their peers as well, which further increased their perception of community in the course, reinforcing their comfort talking to their peers and ultimately their increased attendance. Finally, students indicated that this practice, along with their perception of instructor caring, made them feel like they mattered, which then made them want to attend class more and try harder in the course.

##### Partial effects

In addition to these effects related to effort behaviors, students identified partial effects of this practice (**Figure 4**, black arrows). One of the most notable partial effects that emerged throughout interviews was that the instructor getting to know the class as a whole made students feel less alone in their identities, struggles, and experiences. Some also explained that the practice exemplified and strengthened the inclusive culture of the class. Additionally, students indicated that because of the instructor’s awareness of their outside-of-class commitments, as well as the warm nature of the class and the instructor caring, they felt more relaxed and less stressed about the course. Finally, students explained that both the feeling that they mattered in the course and their perception that the instructor cared made them care more about the class, too.

#### Sharing information about the instructor in class

The course instructor shared personal information about herself during class at multiple points throughout the semester, including in her introduction on the first day of class and when aspects of her life or prior experiences connected to course content. She intentionally chose to share about herself briefly and only when it was relevant to the course so as not to take up too much class time.

##### Direct effects

Students reported that the instructor sharing personal information about herself during class directly promoted three of their effort behaviors (**Figure 5**, red arrows): willingness to seek help from the instructor, attention and engagement during class, and attendance.

**Figure 5:**
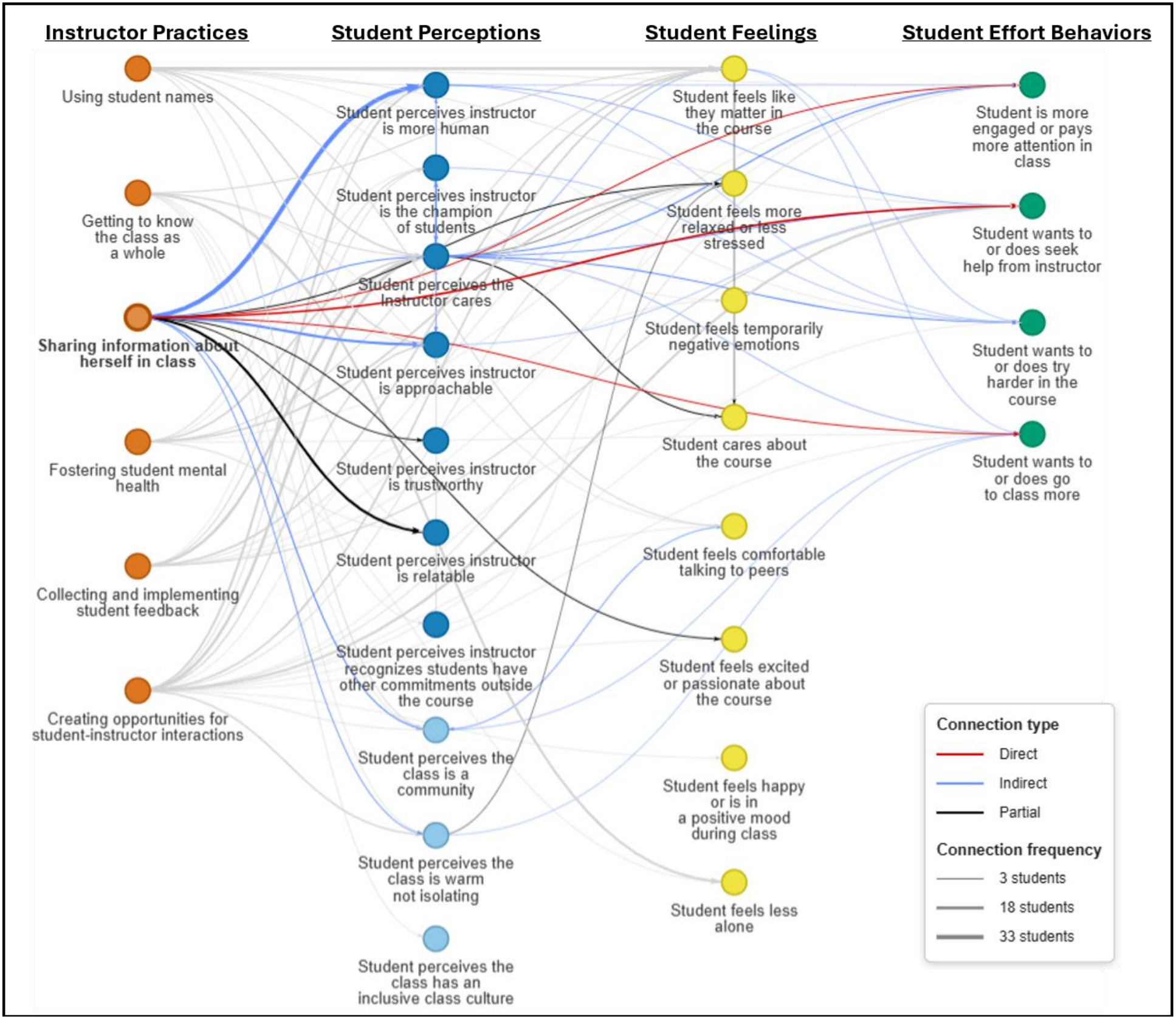
*Sharing information about the instructor pathway map* displaying the cause-effect relationships that students said occurred between the instructor sharing information about herself in class and students’ own perceptions, feelings, and effort behaviors. Each arrow represents a cause-effect relationship explicitly described by at least three students during their interviews, and arrow thickness corresponds with the number of students who mentioned each cause-effect pair. The connection frequency key displays examples of how thick connections with certain frequencies appear to provide anchors for comparison. Red arrows reflect direct effects, blue arrows reflect indirect effects, and black arrows reflect partial effects. Gray arrows reflect cause-effect relationships that were present for other instructor practices unrelated to getting to sharing information about herself in class.

##### Indirect effects

Based on student insights, the instructor sharing personal information about herself also indirectly promoted student effort behaviors, primarily operating through changes in students’ perceptions (**Figure 5**, blue arrows). For example, students explained that the instructor sharing about herself during class made them perceive her as more human, which then increased their willingness to seek help from her, increased their class engagement, and made them want to try harder in the course. Students also explained that the practice showed them that the instructor cared, which led to an increase in all four of their effort behaviors, as well as an increase in their perception of the instructor’s humanness. Additionally, some students described that the instructor caring made her seem like a champion of students, further increasing their motivation to try, and made them feel like they mattered within the course, further promoting their engagement and attendance. Students also indicated that the practice, as well as the instructor caring, made her seem more approachable, which increased their help-seeking tendencies. Additionally, student perceptions that the instructor was approachable and a champion of students further contributed to their perceptions of instructor caring. Finally, students expressed that the practice made the class seem warm and led to a strong class community, both of which made them want to go to class more. Students’ perceptions of community in the course made them feel more comfortable talking to their peers, which reinforced their perception of course community, ultimately promoting their increased desire to attend class.

##### Partial effects

Students also indicated that the instructor sharing personal information about herself during class had partial effects (**Figure 5**, black arrows), such as making her seem more trustworthy and relatable and making them feel more excited or passionate about the course. Additionally, students explained that the practice made them feel less stressed or more relaxed about the class, and this feeling was further reinforced by their perceptions that the class was warm and that the instructor cared. Finally, students explained that their perception that the instructor cared caused them to care more about the course, too.

#### Fostering student mental health

The instructor attempted to normalize and foster student mental health in multiple ways throughout the term, including by assigning students to engage in wellness practices and by incorporating brief, evidence-based mindfulness practices into the course.

##### Direct effects

Students described direct connections between the instructor’s attempts at normalizing and fostering mental health and the promotion of two effort behaviors: attention and attendance (**Figure 6**, red arrows); according to students, the practice helped enhance their engagement and attention during class, and it made them want to attend class more.

**Figure 6:**
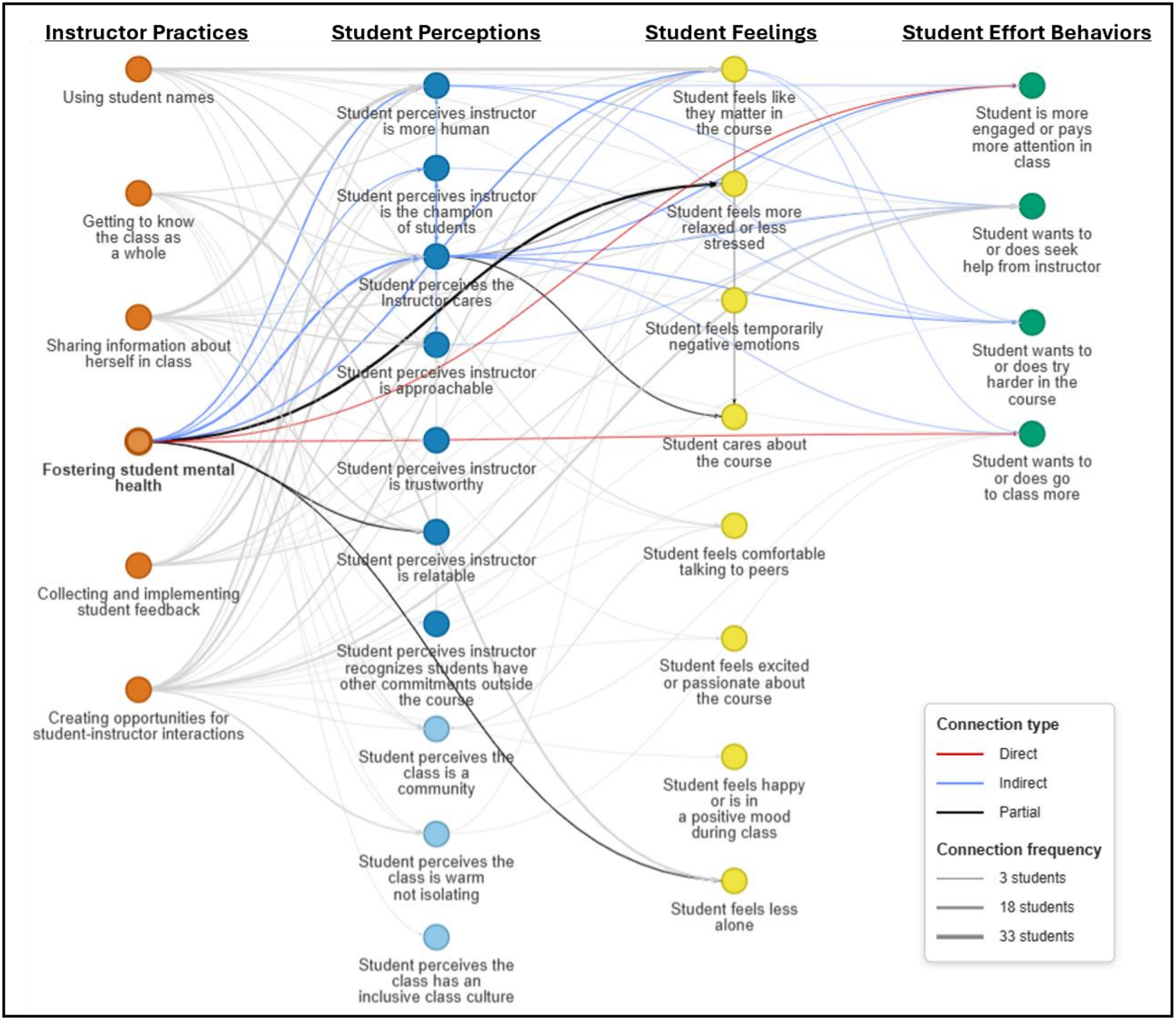
*Fostering student mental health pathway map* displaying the cause-effect relationships that students said occurred between the instructor’s attempts at normalizing and fostering student mental health and students’ own perceptions, feelings, and effort behaviors. Each arrow represents a cause-effect relationship explicitly described by at least three students during their interviews, and arrow thickness corresponds with the number of students who mentioned each cause-effect pair. The connection frequency key displays examples of how thick connections with certain frequencies appear to provide anchors for comparison. Red arrows reflect direct effects, blue arrows reflect indirect effects, and black arrows reflect partial effects. Gray arrows reflect cause-effect relationships that were present for other instructor practices unrelated to getting to the normalization and fostering of student mental health.

##### Indirect effects

Based on student sentiments, this practice also indirectly led to student effort behaviors, operating through changes in student perceptions of the instructor and student feelings, rather than their perceptions of the course (**Figure 6**, blue arrows). The practice made the instructor seem more human and showed that she was a champion of students, which increased their tendency to seek help from the instructor, increased their attention and engagement during class, and/or caused them to want to try harder in the course. Students also perceived that the practice showed that the instructor cared, which then led to an increase in all four of their effort behaviors; further, students explained that their perception of instructor caring made the instructor seem more human and more like a champion of students, reinforcing the pathways from those perceptions to the effort behaviors of student help seeking and trying. Additionally, students explained that the instructor caring made her seem more approachable, which increased their help-seeking tendencies. Student perceptions that the instructor was approachable and a champion of students also further increased how caring the instructor seemed to students. Finally, students indicated that both the instructor’s efforts to normalize and foster mental health and their perception that the instructor cared made them feel they mattered in the course, which then made them want to try harder and attend class more.

##### Partial effects

The instructor’s efforts to normalize and foster mental health resulted in partial effects (**Figure 6**, black arrows) including making the instructor seem relatable and making students feel less alone in their own struggles and experiences. Students also indicated that the practice, as well as their perception that the instructor cared, made them feel more relaxed or less stressed in class. Further, students explained that both their feeling that they mattered in the course and their perception that the instructor cared made them care more about the course, too.

#### Collecting and implementing student feedback

Throughout the semester, the course instructor collected student feedback through multiple methods, including at the individual and class level and both in person and remotely. The instructor then intentionally made changes to the course based on the feedback she received, and she informed students that she was making changes based on their input.

##### Direct effects

Students indicated that the instructor’s collection and implementation of feedback resulted in a direct promotion of two of their effort behaviors: their tendency to seek help from the instructor and their attention and engagement during class (**Figure 7**, red arrows).

**Figure 7:**
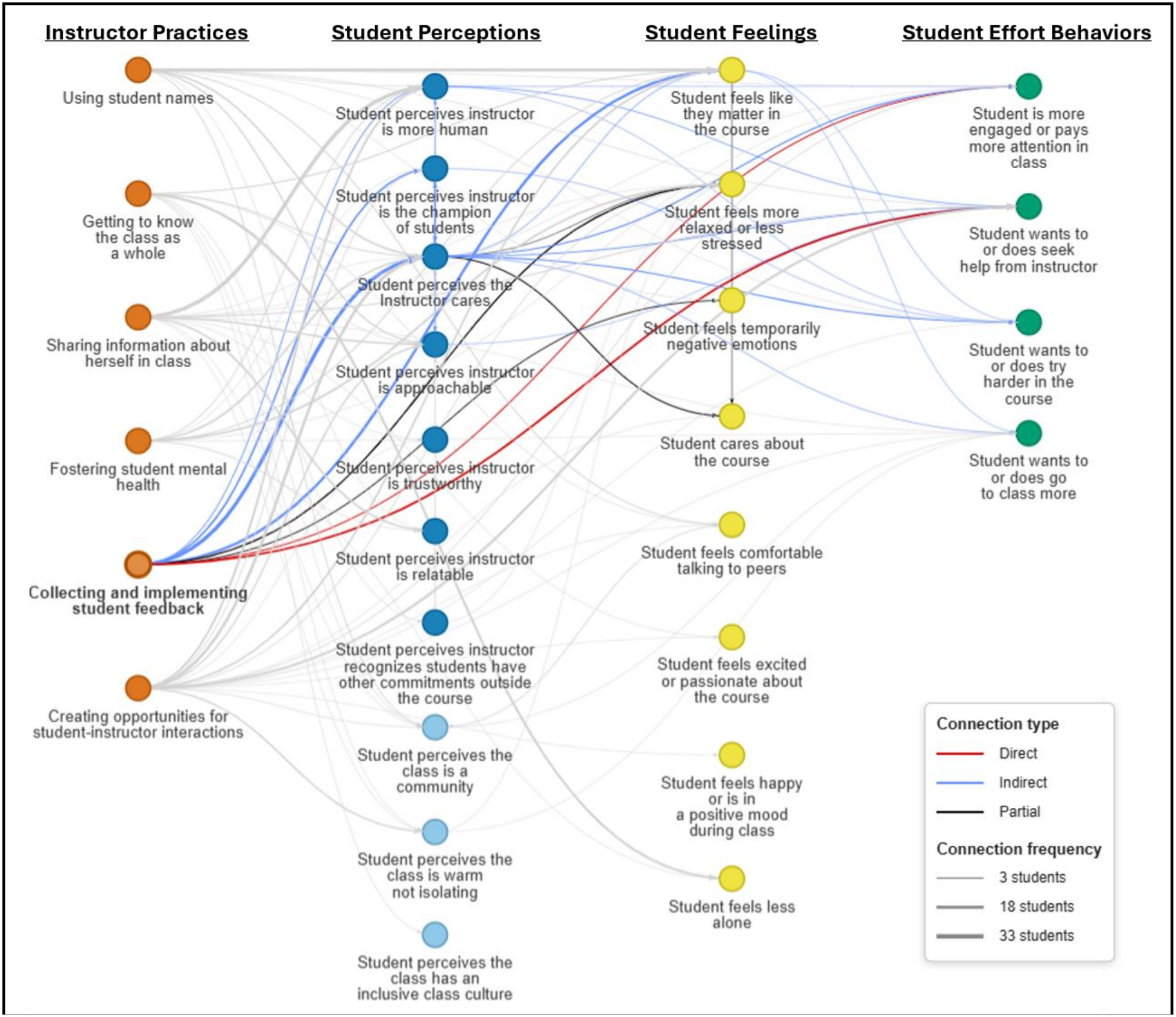
*Student feedback pathway map* displaying the cause-effect relationships that students said occurred between the instructor’s collection and implementation of student feedback and students’ own perceptions, feelings, and effort behaviors. Each arrow represents a cause-effect relationship explicitly described by at least three students during their interviews, and arrow thickness corresponds with the number of students who mentioned each cause-effect pair. The connection frequency key displays examples of how thick connections with certain frequencies appear to provide anchors for comparison. Red arrows reflect direct effects, blue arrows reflect indirect effects, and black arrows reflect partial effects. Gray arrows reflect cause-effect relationships that were present for other instructor practices unrelated to getting to the collection and implementation of student feedback.

##### Indirect effects

Through indirect pathways, we found that the instructor’s use of feedback promoted all four effort behaviors, operating through changes in student perceptions of the instructor and student feelings (**Figure 7**, blue arrows). Most commonly, students explained that this practice led them to perceive that the instructor cared, which then increased all four of their effort behaviors. Students also indicated that the instructor’s use of feedback, as well as their own perception that the instructor cared, made the instructor seem like a champion of students because she seemed to prioritize student learning and success in her course design, which then caused students to want to try harder in the course and further contributed to their perception that the instructor cared. Additionally, many students explained that the adaptive nature of the instructor’s teaching through feedback, as well as her caring nature, made her seem more human, which made students more willing to seek help from the instructor, increased their attention and engagement during class, and made them want to try harder in the course. Further, students described that the instructor’s use of feedback and their perception that she cared made them feel they mattered in the course because they felt they had a voice and could change the trajectory of the course through their contributions, which then made them want to attend class more and try harder within it. Finally, students explained that seeing how much the instructor cared made her seem more approachable, which then further reinforced student perceptions of instructor caring and increased their help-seeking tendencies.

##### Partial effects

Based on student insights, implementation of feedback also led to partial effects (**Figure 7**, black arrows), such as some students feeling more relaxed or less stressed about the course because they knew they could voice any concerns that arose. This feeling was reinforced by students’ perception that the instructor cared. Additionally, some students explained that both their perception that the instructor cared and their feeling that they mattered in the course made them care more about the class themselves. Finally, some students described that the instructor’s use of feedback caused them to feel a temporary negative emotion, particularly if the instructor’s changes did not align with their personal preferences or needs. However, these students typically discussed that their negative emotions were short-lived because the instructor continued to collect and implement feedback, making further improvements over time.

#### Creating opportunities for student-instructor interactions

Throughout the semester, the instructor created opportunities for students to interact with her before, during, after, and outside of class.

##### Direct effects

Students indicated that the instructor creating opportunities for student-instructor interactions directly promoted all four effort behaviors (**Figure 8**, red arrows).

**Figure 8:**
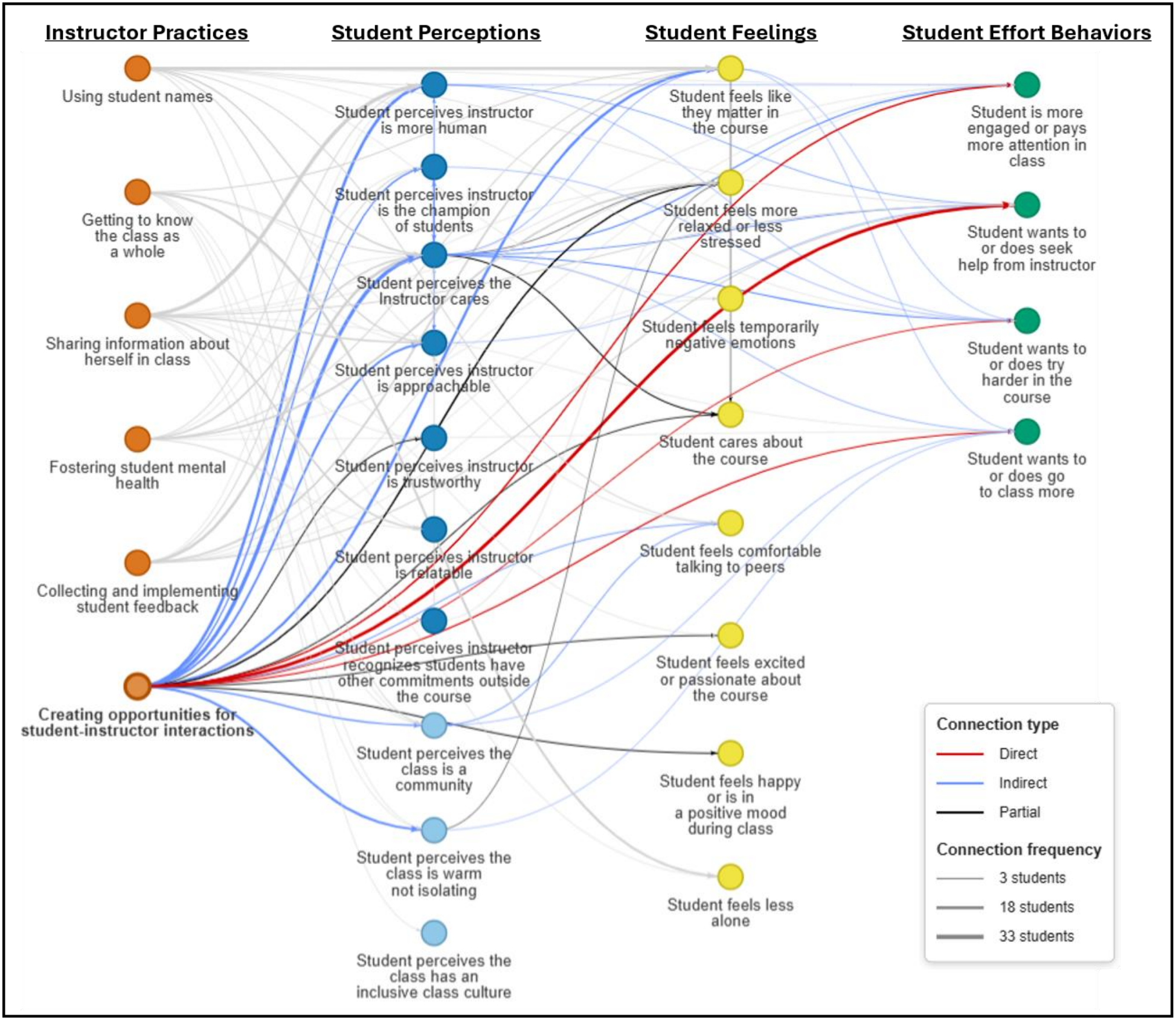
*Student-instructor interactions pathway map* displaying the cause-effect relationships that students said occurred between the instructor creating opportunities for student-instructor interactions and students’ own perceptions, feelings, and effort behaviors. Each arrow represents a cause-effect relationship explicitly described by at least three students during their interviews, and arrow thickness corresponds with the number of students who mentioned each cause-effect pair. The connection frequency key displays examples of how thick connections with certain frequencies appear to provide anchors for comparison. Red arrows reflect direct effects, blue arrows reflect indirect effects, and black arrows reflect partial effects. Gray arrows reflect cause-effect relationships that were present for other instructor practices unrelated to getting to creating opportunities for student-instructor interactions.

##### Indirect effects

Interaction opportunities indirectly promoted all four effort behaviors by influencing student perceptions of the instructor, perceptions of the course, and course-related feelings (**Figure 8**, blue arrows). Most frequently, students indicated that by creating opportunities for student-instructor interactions, the instructor showed how much she cared about the course and the students within it, and this perception led to an increase in all four effort behaviors. Further, students explained that the practice, as well as their perceptions of instructor caring, made the instructor seem more human, more approachable, and like a champion of students, each of which reinforced their caring perceptions, increased their help-seeking tendencies, increased their attention and engagement during class, and/or made them want to try harder in the course. Similarly, participants described that both the instructor creating opportunities for interaction, as well as the instructor caring, made them feel like they mattered within the course, which then made them want to try harder and attend class more. The instructor’s interaction opportunities also improved student perceptions of the course by making it seem warm and by promoting a strong sense of community, both of which caused students to want to attend class more; additionally, students explained that the practice helped them feel more comfortable talking to and interacting with their peers, which then further strengthened their perception of course community, reinforcing their comfort during peer interactions and ultimately their increased motivation to attend class.

##### Partial effects

In addition to these effects related to effort behaviors, students expressed that the practice resulted in partial effects (**Figure 8**, black arrows), including feeling more excited or passionate about the course and feeling happy or other positive emotions during class time. Further, students explained that the interaction opportunities made them feel less stressed or more relaxed about the course, which was reinforced by the warm nature of the class and the instructor caring, and made them care more about the class, which was reinforced by their feelings of mattering and their perception that the instructor cared, too. Finally, students indicated that the practice made the instructor seem more trustworthy as an educator because they had spoken to her before and knew they could continue to interact with her if they needed to.

## Discussion

The confluence of technology and generative AI pose a threat to authentic student engagement by facilitating artificial effort within active learning undergraduate science courses. An abundance of extant research suggests that when students complete content-related tasks, have increased time on task, and engage in repeated testing, they learn more (Dunlosky et al., 2013; Karpicke & Roediger, 2008; National Research Council, 2000), which led to widespread, national recommendations for the adoption of low-stakes outside-of-class assessments and in-class participation in active learning undergraduate science courses (AAAS, 2011; Armbruster et al., 2009; Brame, 2016; S. Freeman et al., 2011; Kenney & Bailey, 2021; Schrank, 2016). However, prior evidence showing that active learning increases student learning and achievement was collected before these changes in technology and generative AI (Deslauriers et al., 2011, 2019; Eddy & Hogan, 2014; S. Freeman et al., 2014; Haak et al., 2011; Theobald et al., 2020; Yannier et al., 2021). Artificial effort decouples students’ task completion and time on task from their learning, which means these metrics may no longer function as a proxy for student learning and cognitive engagement in active learning environments. Our findings offer a partial solution as they suggest that active learning science instructors may be able to increase student motivation and promote authentic student effort by implementing certain instructional practices.

### Instructor practices can promote student effort behaviors

Our approach and findings provide proof of concept that students perceive that certain instructor practices can promote their effort behaviors in large undergraduate active learning science courses. This does not mean that these are the only instructor practices that could promote student effort behaviors, but rather that it is possible to connect instructor practices to effort behaviors, often by altering students’ perceptions and feelings. Each of the effort behaviors reported by students has been associated with positive academic performance outcomes (Carini et al., 2006; Credé et al., 2010; Credé & Phillips, 2011; Kahu, 2013; Kane et al., 2021; Lei et al., 2018; Newman, 1994; Richardson et al., 2012; Risko et al., 2012; Sun et al., 2018; Zimmerman, 2002). Specifically, student attention and engagement have been associated with greater student learning and higher academic achievement in college courses (Carini et al., 2006; Kahu, 2013; Kane et al., 2021; Lei et al., 2018; Risko et al., 2012), and increased motivation to try reflects students’ general willingness to invest effort into course-related tasks, a form of effort regulation that has been associated with higher course performance and academic achievement among college students (Credé & Phillips, 2011; Richardson et al., 2012). Further, student help-seeking has been associated with greater course performance and self-regulated learning (Newman, 1994; Sun et al., 2018; Zimmerman, 2002), and regular class attendance is one of the strongest behavioral predictors of students’ course performance and college GPA (Credé et al., 2010).

In our study, undergraduate students in an upper-level science course reported that the instructor’s practices directly promoted their effort behaviors. In fact, all of the instructor practices we investigated, except for the instructor getting to know the class as a whole, directly affected at least two effort behaviors. However, we cannot assume there were no mediating factors at play simply because students did not mention them. Though the interviewer attempted to probe each student’s line of causal reasoning, it is possible that some students did not think to mention any mediating factors when describing the impacts of each practice. It is also possible that some students may not be consciously aware of the mediating factors between the implementation of an instructor practice and the shift in effort behaviors that ultimately results. The indirect effects reported provided helpful insight into the mechanisms that may be underlying the direct connections made by students.

Drawing from SDT and the cognitive theory of reciprocal exchange (McCabe, 2003; R. M. Ryan & Deci, 2000, 2017), we hypothesized that the instructor practices would primarily influence student perceptions of the instructor and course environment, and that those perceptions would influence student feelings surrounding the course, ultimately impacting their effort behaviors. Our data support this general hypothesis, as students indicated that our six instructor practices of interest influenced many of their perceptions and feelings, which then connected to student effort behaviors.

### SDT and reciprocal exchange support the feelings and perceptions that mediate the relationship between instructor practices and student effort behaviors

In alignment with SDT (R. M. Ryan & Deci, 2000, 2017), students described that the instructor practices influenced many of their perceptions about their relatedness with the instructor, explaining that the practices made the instructor seem more human, caring, approachable, trustworthy, and relatable overall. Instructor caring emerged as a particularly cross-cutting mediator; all six of the instructor practices led to student perceptions of instructor caring, and instructor caring then contributed to five other mediating perceptions and feelings and promoted all four effort behaviors. This finding can likely be explained in part because we directly asked students about their perceptions of the instructor caring, while concomitantly demonstrating the role that this construct can play in fostering authentic student effort. Prior literature has shown associations between student perceptions of instructor caring and higher levels of student engagement, greater student willingness to work hard, and increased student willingness to seek help and support from their instructors (Dickinson & Kreitmair, 2021; Guzzardo et al., 2021; Harper & Thiry, 2024; A. C. Miller & Mills, 2019; Teven & McCroskey, 1997; Y. Wang & Derakhshan, 2023); however, to our knowledge, our findings in this study offer some of the first evidence detailing potential pathways through which instructor caring can promote student effort behaviors.

In addition to relatedness, our findings also provide support for the role of the second component of SDT, autonomy, in promoting authentic student effort because feeling that one’s perspective matters is a component of autonomy within education (Patall & Zambrano, 2019; Reeve & Jang, 2006). In the current study, participants often described their feelings of mattering in terms of feeling as though they had autonomy in making meaningful recommendations and decisions within the structure of their active learning science course. Five of the six instructor practices, as well as student perceptions of instructor caring, each led to student feelings of mattering in the course (Rosenberg & McCullough, 1981). Student mattering then promoted two student effort behaviors: trying and attendance, which emphasizes the potential role of autonomy in promoting authentic effort (R. M. Ryan & Deci, 2000, 2017). This work confirms instructor intuition that they are able to deploy particular practices that make students feel as though they matter, even within a large class (Caquineau, 2025; Pychyl et al., 2021). In alignment with SDT (R. M. Ryan & Deci, 2000, 2017), the current study emphasizes that instructor practices that help students feel that their perspectives are valued and that they can make meaningful contributions within the course may support their sense of autonomy, a central component to self-endorsed motivation and authentic effort, demonstrated by students wanting to try harder and attend class more as a result.

Feelings related to competence, the third component of SDT, did not commonly emerge within the networks. However, the practices probed in this study were not particularly aligned with student self-efficacy within the active learning science course. Students did report feeling more comfortable talking to their peers, but this feeling was not linked to any effort behaviors. We do not interpret the absence of feelings related to competence to mean that it is not important for promoting effort behaviors. Instead, we suggest that investigating instructor practices deployed to build academic self-efficacy within active learning courses, such as error framing or presenting student mistakes as natural and valuable to the learning process (Bell & Kozlowski, 2008; Steele-Johnson & Kalinoski, 2014), providing repeated low-stakes opportunities to contribute and engage through active learning practices (Edmunds & Leggett, 2024; Meer & Chapman, 2014), and allowing thinking before group discussion (Cooper et al., 2021; Manda, 2025; Samaila et al., 2024), may illuminate a new competence-focused pathway to effort behaviors that we did not study.

Finally, based on the cognitive theory of reciprocal exchange (McCabe, 2003), we hypothesized that if students perceived their instructor seemed to feel positively or care about the course and the students within it, students would put more effort into the course to maintain fairness and avoid letting the instructor down. Indeed, our study adds to limited literature documenting reciprocal caring in college courses (A. C. Miller & Mills, 2019) and identifies resulting benefits within active learning science courses. Within our study, instructor caring promoted all four of the effort behaviors. Additional perceptions inductively emerged from the interviews, which also alluded to the importance of reciprocal exchange, including perceiving the instructor as a champion of students, which promoted student trying within the course. This suggests that instructors may be able to promote student effort behaviors in their large courses by making their own efforts visible within the class, as this may encourage student reciprocity. Many instructor tasks are invisible or happen outside of the physical classroom, so using instructor talk may be a way to help clarify the instructor’s external efforts and behaviors (Seidel et al., 2015; Staudt Willet & He, 2024).

### The isolated value of fostering positive student perceptions and feelings

In the current study, student perceptions and feelings are viewed as important influences on effort behaviors. However, we argue that they are also valuable in their own right. For example, students described that because of these instructor practices, they perceived the instructor as more trustworthy and relatable, they perceived the class had an inclusive culture, and they felt a variety of emotions such as increased care and excitement about the class and decreased stress and loneliness in their experiences. Though students in our study did not describe connections between these variables and their effort behaviors, many of them have been described and shown to act as crucial precursors for other valued academic outcomes, such as student achievement and degree persistence (Bordbar et al., 2025; Brame, 2019; Camacho-Morles et al., 2021; Cavanagh et al., 2018; Eisenberg et al., 2009; Finn et al., 2009; Walton et al., 2015; Zumbrunn et al., 2014). Further, prior studies have found that factors such as instructor relatability and homophily, instructor trustworthiness, and student excitement are associated with increased motivation and engagement (Frisby & Martin, 2010; Martin et al., 1997; Myers et al., 2009; Myers & Huebner, 2011; Pekrun & Linnenbrink-Garcia, 2012; Thacker et al., 2022), indicating that these variables may still hold the potential to influence student effort behaviors even if participants in our study did not identify those connections.

### Future directions: Leveraging causal mapping to understand the impacts of instructor practices on student effort behaviors in other undergraduate science courses

To conduct this study, we adapted causal mapping (Axelrod, 1976; Bryson et al., 2004; Powell et al., 2024), a method of qualitative data analysis that we argue is underutilized and potentially valuable to apply within undergraduate science education research. In contrast to many common approaches to qualitative coding, causal mapping allows researchers to examine causal relationships that research participants describe between variables, rather than identifying themes in isolation (Braun & Clarke, 2006; Clarke & Braun, 2017; Saldana & Omasta, 2016). Although causal mapping is dependent on participants’ perceptions of cause-effect relationships and does not directly measure those variables, it provides a holistic view of what can result from a practice or intervention. Further, it is often a more feasible approach to evaluating educational interventions than quantitative randomized controlled trials, as it requires far fewer participants and conditions. However, causal mapping can also serve as a theoretical foundation for randomized controlled trials because it provides insights into which variables may be important to measure in a subsequent study. In fact, any individual arrow or pathway within a cause-effect network could be the focus of a future randomized controlled trial, allowing researchers to test whether particular perceived causal relationships are empirically supported in science education. We hope that other researchers will apply causal mapping to a) test our model in other contexts where instructors are deploying similar practices, and b) identify additional instructor practices that can promote effort behaviors, as this could inform novel recommendations for improving undergraduate science education.

### Limitations

This work provides proof of concept that instructor practices have the potential to promote student effort behaviors and identifies potential mediating student perceptions and feelings. Because some indirect pathways combine relationships described by different participants, they represent potential mechanisms across the sample rather than complete causal sequences necessarily experienced by individual students (Powell et al., 2024). This study was conducted in a single large-enrollment active learning science course taught by one instructor who implemented all six of our instructor practices of interest. Students’ perceived impacts of these practices may vary not only based on how an instructor implements each practice (Stains et al., 2017), but also based on the characteristics of the instructor and the course in which they are delivering the practices (e.g., course modality) (Chávez & Mitchell, 2020; MacNell et al., 2015; Means et al., 2013). Even within the course we studied, we cannot assume that additional impacts did not result from these practices as there could be other effects that students were not consciously aware of or did not identify as relevant during our interviews (Nisbett & Wilson, 1977). Further, it may be difficult for students to disentangle the effects of each of the six instructional practices because they experienced all of them within the same class; when students attributed an outcome to a particular practice, it is possible that their interpretation of that practice was influenced by the broader pattern of instructor behaviors they experienced throughout the course. Thus, the specific results from this study are not intended to be generalizable across all instructors or courses, nor are they intended to act as an exhaustive list of what could result from the six instructor practices we investigated. Instead, this work is meant to be a starting point for future studies that can examine how these instructor practices affect students in isolation and in other courses taught by instructors with a variety of backgrounds and methods of implementation to broaden our understanding of their impacts on student effort.

Further, we did not measure the impacts of these instructor practices on students directly but rather assessed student perceptions of their impacts. Relatedly, while some students explicitly discussed increasing certain effort behaviors as a result of an instructor practice, perception, or feeling (e.g., they came to class more, they tried harder in the course), others described an increased motivation to engage in effort behaviors but did not specifically state that the behavior increased (e.g., they wanted to go to class, they felt motivated to try harder). Based on the data we collected, we cannot determine whether students’ increased motivation translated into increased effort within the course (Jerolmack & Khan, 2014), but our network serves as a framework that can be empirically tested by future studies.

A strength of the present study is that we did not directly probe most of the specific perceptions, feelings, or effort behaviors that students discussed during their interviews, yet at least three students brought up each of the causal relationships that were present in our cause-effect network; the spontaneous recurrence of these relationships suggests they were salient for students and lends additional support to our findings (G. W. Ryan & Bernard, 2003; Weller et al., 2018). Notably, there were some exceptions to this; we did probe about the instructor caring, the instructor seeming human, and the course feeling warm and inclusive in order to explore our theory-driven hypotheses, which means that the frequency with which these perceptions arose in our interviews should not be compared to the frequencies of ideas that emerged inductively.

Finally, our study is subject to selection bias in our sample based on who was willing to participate in a research interview about their course experiences in exchange for extra credit; however, we were able to recruit over half (56%) of all students in the course to participate in an interview, minimizing this potential bias. Aside from a greater percentage of women participating in the study, the demographics of the 55 students who were randomly assigned to this interview protocol closely aligned with the demographics of students in the whole class, including their prior college GPA and the course grade they obtained.

## Conclusion

This study adapted causal mapping approaches to explore the pathways through which instructor practices can promote student effort behaviors, encompassing direct pathways, as well as indirect pathways that operate through mediating variables including students’ perceptions of the course and instructor as well as their feelings. We examined the potential impacts of six instructor practices: using student names, getting to know the class as a whole, sharing information about oneself during class, fostering student mental health, collecting and implementing student feedback, and creating opportunities for student-instructor interactions. We found that these practices promoted four student effort behaviors, including increased student attention and engagement, trying, help-seeking, and attendance. Multiple student perceptions and feelings emerged as potential mediators between these instructor practices and student effort behaviors, such as student perceptions of instructor caring, instructor approachability, instructor humanness, and course community, as well as student feelings of mattering. Our findings suggest that active learning science instructors may be able to combat student artificial effort by implementing practices that foster perceived relatedness, feelings of autonomy, and perceptions that evoke reciprocity among students, ultimately promoting effort behaviors.

## Declarations

## Availability of data and materials

The interview data generated and analyzed during the current study are not publicly available to protect participant confidentiality. Relevant interview questions and coding rubrics are available in the **Supplemental Material**.

## Authors’ contributions

B.A.E., K.F.H., S.E.B., and K.M.C. contributed to the conception and design of this study. B.A.E. conducted all research interviews, and B.A.E., S.E.B., M.B., J.K., Z.K., and K.F.H. were involved in analyzing the resulting qualitative interview data. K.F.H. created the network and pathway maps used to visualize our findings. B.A.E. and K.M.C. drafted the manuscript, and these authors, along with K.F.H. and S.E.B., revised the manuscript for important intellectual content. All authors read and approved the final manuscript for publication.

## Acknowledgements

We would like to thank members of the ASU Research for Inclusive STEM Education Center for their feedback at critical points in this work. We would also like to thank our interview participants for sharing their experiences and perspectives with us.

