## Supplemental Materials for "Using causal mapping to document the perceived relationship between instructor practices and undergraduate student effort in an active-learning science course"

Supplemental File 1: Descriptions of instructional practices………………………………………2-5

Supplemental File 2: Interview Protocol……………………………………………………………..6-8

Supplemental File 3: Post-interview demographic survey questions……………………………….9

Supplemental File 4: Codebook……………………………………………………………….…..10-14

Supplemental File 5: Perceptions, feelings, & effort behavior quote tables…………………..15-17

Supplemental File 6: Cause-effect quote tables…………………………………………………18-27

**Supplemental File 1: Descriptions of instructional practices**

Using student names:

Since it can be very difficult for many instructors to learn and remember the names of all students in their large-enrollment courses, the instructor of this course made use of two key strategies to try to use student names even when she did not remember them. First, the instructor had all students create a name tent on the first day of class. In this case, the name tent was a folded piece of construction paper on which students were asked to write their names, and they were welcomed to include their pronouns as well if they were comfortable. The instructor asked students to keep the name tent with them and place it in front of them every day during class so that all members of the teaching team, as well as other students, could see and use student names when interacting with them. Second, during the first month of the class, the instructor printed a course roster list and kept it with her on a clipboard as she spoke with students before or after class, when students’ name tents were often not in front of them. When she interacted with students during these times, she asked them their names and made a note of which students she spoke to, allowing her to connect students’ faces with their written names when she met them. All members of the instructional team used student names whenever possible; notably though, student names were never used for cold calling, or calling on them to answer questions in front of the class, to minimize potential student anxiety in the classroom, and students were explicitly told their names would never be used for this purpose.

Getting to know the class as a whole:

The instructor distributed a ‘Get-To-Know-You’ survey during the first week of class. The purpose of this survey was two-fold; first, the instructor was able to gain an understanding of the population of students who were in her course for that particular semester, and second, the instructor spent a small amount of class time sharing aggregated information from the survey with students so that they could better understand who their peers were. The survey asked students to share information about their identities, backgrounds, and demographics. Students completed this survey as a course assignment and were therefore required to take it, but they were allowed to skip or select “Decline to state” for any question they did not wish to answer. The instructor then created graphs displaying aggregated results from the survey and spent approximately three minutes of class time talking students through the results. When doing so, she intentionally avoided emphasizing cases when very few students had a particular identity, and she instead emphasized when many students held an identity that students may not have expected. For example, in this particular class, many students struggled with anxiety or depression, and many students had to commute a long way to campus, so the instructor emphasized these characteristics with the goal of helping students feel less alone in their experiences.

Sharing information about herself in class:

The instructor shared information about herself at multiple points during the semester. During the first day of class, she shared information about three main areas of her life. She shared about her hobbies and favorite things, including her favorite movie, favorite sport, and favorite pastimes; for example, she shared that she enjoys hiking and included pictures of herself at various local locations. She also shared that she has a pet dog, and she invited students to share pictures of their own pets with her. Finally, she shared that she was part of the LGBTQ+ community. All of these items were intentionally shared based on previous research showing that introducing students to their teacher’s lifestyle and hobbies diminish the perceived distance between the teacher and students. Throughout the semester, the instructor used her dog as an example when teaching about various physiological processes, and she also shared information about the graduate student research she conducted related to the course content. She also shared that she has depression when discussing results from the week 1 get-to-know-you survey (see “Getting to know the class as a whole” and “Normalizing and fostering student mental health”). Every instance of sharing was brief and incorporated intentionally to enhance student memory and learning of course content, rather than distract or take time away from it.

Normalizing and fostering student mental health:

The instructor aimed to normalize student mental health struggles and foster student wellness in multiple different ways. First, during the class-wide presentation of the ‘Get-To-Know-You’ survey results (see “Getting to know the class as a whole”), she shared that like many students in the class, she struggles with depression. Throughout the term, when appropriate, she made connections between mental health and physiological processes to demystify and normalize various mental health issues. Additionally, in order to help all students gain a better understanding of the potential physiological benefits of wellness activities, she created an assignment in which students had to complete a wellness activity of their choice; while students had the option to complete a wellness activity independently, such as going for a run or relaxing with their pet, she also provided structured opportunities for potential activities they could participate in, such as attending a sound bath or going bird watching around campus with a professor. Finally, the instructor incorporated small wellness activities, such as breathing exercises and positive affirmations, into the class during high-stress points in the semester such as right before course exams.

Collecting and implementing student feedback:

The instructor collected student feedback consistently throughout the term and implemented student insights as frequently as she could. She did this in three ways. First, she set up a class Google Form at the beginning of the semester. Students were told to submit any questions they had about the class to this Google Form, and the instructor consistently monitored it and responded to each question within 1-2 days. The instructor posted her responses to each question on the online course page so that all students had the opportunity to not only have their own question answered but also read through the instructor’s answers to their peers’ questions. Occasionally, the instructor incorporated students’ Google Form questions or suggestions into future course assignments or class periods, and when she did so, she informed the class that the idea came from one of their peers. Second, she used iClicker polls to ask students about their preferences about classroom practices, and she implemented changes to the course based on the preferences students expressed. Finally, the instructor asked students to complete multiple online course reflections throughout the term that inquired about how the course was going for the student and what they thought could be improved. She adjusted the course for the remainder of the semester based on student insights and made explicit with students that their feedback informed those changes.

Creating opportunities for student-instructor interactions:

The instructor intentionally created many opportunities for student-instructor interactions throughout the course, including before, during, after, and outside of class.

*Before class:* Before class each day, the instructor arrived at the classroom 15 minutes early so that she was available to engage with students. She walked around the room during this time and approached students, rather than only engaging with students who approached her, so that even students who may not normally take the initiative to interact with their instructors had the chance to in this course. She asked students questions about non-content topics, such as what they did over the weekend, the weather, their hobbies, or their other courses, and she aimed to talk with new students each day so that she could interact with as many students as possible throughout the term.

*During class:* During class, due to the active learning nature of the course, students were consistently problem-solving as they worked on clicker questions and worksheets. While students had the option to work independently, they were encouraged to work in pairs or small groups. While students worked through each question, all members of the teaching team, including the instructor, walked up and down the aisles of the classroom to observe group discussions, answer student questions, and probe students for the reasoning behind their answers. This structure offered multiple levels of interaction among students and between students and the instructional team, and it also offered the instructor insights about how students were performing so she could update the level and pace of instruction in real time.

*After class:* After each class period, the instructor remained in the classroom until all students had left, and she emphasized to students that she was available during this time to answer any questions students had for her. She stood at the front of the room, and students were able to line up to speak with her; unlike before class, these interactions were always student-initiated and were primarily focused on content rather than small talk.

*Outside of class:* Outside of class, the instructor utilized electronic communication and office hours to interact with students. Specifically, the instructor sent out personalized emails to students who performed particularly well on exams to congratulate them, to students who had a high number of absences in order to see if she could support them in any way, to students who asked particularly thought-provoking questions in the class Google Form (see “Collecting and implementing student feedback”), and to students who gave particularly insightful responses to class assignments. In addition to electronic communication, the instructor and other members of the teaching team also held office hours and strongly encouraged students to attend. At multiple times throughout the term, the instructor verbally encouraged the class to come chat with her during office hours, even about non-instructional material, and she provided a small amount of extra credit each time students attended office hours with any members of the teaching team (up to 3 times during the semester).

Importantly, some of these opportunities for interaction created opportunities for students to interact with other members of the instructional team in addition to the course instructor. However, during our interviews, students were prompted to focus on the interactions they had with the course instructor specifically, and only responses related to their interactions with the course instructor are presented in the paper.

**Supplemental File 2: Interview Protocol**

Protocol Introduction:

Thank you for agreeing to complete this interview. I work with a team to study ways to improve the experiences of undergraduate biology students. Importantly, there are no right or wrong answers to any of the questions I’m going to ask you, and this interview is completely confidential and anonymous, which means that none of your instructors, including [Instructor Name] and other members of the [Course Name] teaching team, will know what you say here. With that in mind, we’d encourage you to be as honest as possible because we are hoping to use your insights to help improve [Course Name]. If you love something, we want to hear about it. If you hate something, we also want to hear about it! To help make sure you feel comfortable being honest, I am going to keep my camera off, and we encourage you to keep your camera off as well.

The interview will take about an hour. I am going to ask you a series of questions, and sometimes it might feel like you’ve already answered a question that I ask, but that’s OK. Just feel free to elaborate on your previous answer because I have to ask you all of the questions on my list. Also, from time to time you might hear me typing notes. This is not me writing about you; it is just me reminding myself to ask you about something else when you’re done talking.

Interview Questions Analyzed:

1. First, I want you to think about how [Course Title] feels compared to your other large college science courses, and when I say large college science courses, I mean science classes you’ve taken so far in college that have more than 50 students in them. To what extent does [Course Title] feel different from most of the other large college science classes you’ve taken?
   a. If it feels different, what about it feels different?
   b. How does that difference actually affect you?
2. I want to talk about some specific things that [Instructor Name] has done and continues to do in class so that you can weigh in about how, if at all, those practices impact you.
   a. First, [Instructor Name] tries to use student names when talking to you all. She’s done this in a couple of different ways, such as by using the clipboards when talking to students before and after class, and using the name tents during class.
      i. Do you think [Instructor Name] using student names in these ways has had a positive, negative, or neutral impact on your experiences in [Course Title]?
         1. Why/how has it specifically impacted your experiences?
   b. [Instructor Name] has also tried to get to know the class as a whole, primarily by having everyone take a survey about their identities and characteristics at the beginning of the semester and sharing out aggregated results in class.
      i. Do you think [Instructor Name] trying to get to know the class as a whole has had a positive, negative, or neutral impact on your experiences in [Course Title]?
         1. Why/how has it specifically impacted your experiences?
   c. [Instructor Name] has also tried to help students get to know who she is by doing things like sharing information about herself on the first day of class and telling stories about her graduate student research.
      i. Do you think [Instructor Name] trying to help students get to know her has had a positive, negative, or neutral impact on your experiences in [Course Title]?
         1. Why/how has it specifically impacted your experiences?
   d. [Instructor Name] has also tried to facilitate personal interactions with students, and she’s done this by greeting students when you enter class, encouraging students to come to office hours, sending some personalized emails to students, and asking and answering student questions before, during, and after class.
      i. Do you think [Instructor Name] facilitating these personal interactions has had a positive, negative, or neutral impact on your experiences in [Course Title]?
         1. Why/how has it specifically impacted your experiences?
   e. [Instructor Name] has also tried to receive and implement student feedback. For example, she has students submit questions to the Google Form, she answers student questions and posts them, she’s used clicker polls to ask students about their preferences in the class, and she’s implemented some student ideas into class lessons and exams.
      i. Do you think [Instructor Name] seeking this feedback has had a positive, negative, or neutral impact on your experiences in [Course Title]?
         1. Why/how has it specifically impacted your experiences?
   f. [Instructor Name] wants to normalize mental health and has tried to do this in a couple of ways, such as by sharing that she has depression, connecting mental health to course material, and providing some options for wellness or mindfulness activities outside of class.
      i. Do you think [Instructor Name] normalizing mental health in these ways has had a positive, negative, or neutral impact on your experiences in [Course Title]?
         1. Why/how has it specifically impacted your experiences?
3. Science classrooms are often considered to be really objective, chilly spaces; in other words, people have said that they can feel isolating, overly competitive, and can encourage people to leave their emotions and identities at the door, rather than bringing their full selves into those spaces. Does [Course Title] feel like that to you? Why or why not?
   a. What emotions, if any, do you remember [Instructor Name] expressing during [Course Title]?
      i. *For each emotion:*
         1. How did [Instructor Name] express that emotion?
         2. Why/how?
         3. Did this have a positive, neutral, or negative impact on your experiences in [Course Title]?
         4. Why/how?
4. Now returning to our question from earlier, with these efforts in mind, to what extent does [Course Title] feel different from most of the other large college science classes you have taken?
   a. If it feels different, what about it feels different?
   b. How does that difference actually affect you?
5. Out of everything [Instructor Name] does, what makes her seem more human or more like a real person?
   a. How, if at all, does [Instructor Name] seeming human impact you?
   b. Is it important to you to have instructors who seem more human? Is that something that matters to you?
      i. Why or why not?
   c. *Note for interviewer: If student brings up instructor humanness earlier in the interview on their own, ask these questions as follow-ups when they mention it and skip these questions at the end*
6. If you were to think about all your experiences in [Course Title], would you say that you feel like [Instructor Name]?
   a. What do you think she cares about?
   b. How can you tell that she cares about those things?
   c. How, if at all, does her caring impact you?
   d. Is it important to you to have instructors who care? Is that something that matters to you?
      i. Why or why not?
      ii. *Note for interviewer: If student brings up instructor caring earlier in the interview on their own, ask these questions as follow-ups when they mention it and skip these questions at the end*

**Supplemental File 3: Post-interview demographic survey questions**

How old are you?

I most closely identify as:

- Man
- Woman
- Nonbinary
- Option not available, please describe: __________________________________________________
- Decline to state

Choose the race/ethnicity with which you most closely identify:

- American Indian, Native American, or Alaskan Native
- Asian (East Asian, Southeast Asian, South Asian, West Asian)
- Black or African American
- Hispanic or Latinx
- Middle Eastern
- Native Hawaiian or other Pacific Islander
- White
- Option not available, please describe: __________________________________________________
- Decline to state

What is your year in school?

- First year
- Second year
- Third year
- Fourth year
- Fifth year or higher
- I have finished my undergraduate degree
- Decline to state

**Supplemental File 4: Codebook**

Practices:

- **Instructor uses student names**: Student discusses the instructor’s attempts at using student names, including through the use of clipboards when talking to students before or after class at the beginning of the semester, using name tents throughout the course, or broadly. Student may discuss the instructor’s attempts at using names in general or a time when the instructor used their name specifically. Student may also respond to a question specifically about the instructor’s use of student names.
- **Instructor gets to know the class as a whole**: Student discusses the instructor’s attempts at getting to know the class as a whole, including by asking students about their personal identities and characteristics in the week-1 “Get-to-know-you” survey, sharing out aggregated results from that survey with the class, or other ways the instructor showed that she was trying to understand who was in the class overall. Student may also respond to a question specifically about the instructor’s attempts at getting to know the class as a whole.
- **Instructor shares information about herself in class**: Student discusses the instructor sharing information about herself during class, including about her research, hobbies, interests, pets, identities, undergraduate experiences, aspects of her life that relate to course content, or other information the instructor told students throughout the semester. Student may also respond to a question specifically about the instructor sharing information about herself.
- **Instructor normalizes and fosters student mental health and wellness**: Student discusses the instructor’s attempts at normalizing and valuing student mental health and wellness, such as sharing that she has depression, incorporating a mindfulness activity as a class assignment, connecting mental health to physiology course material, having students write positive affirmations, trying to reduce student anxiety around exams, other specific practices, or in general. Student may also respond to a question specifically about the instructor’s attempts at normalizing and fostering student mental health and wellness.
- **Instructor collects and implements student feedback**: Student discusses the instructor collecting and/or implementing student feedback throughout the term, such as through the class Google Form, through iClicker polls, through feedback surveys, through other specific methods, or in general. Student may specifically talk about the importance of the instructor implementing the feedback she collected. Further, student may discuss the instructor asking for and implementing feedback in general or may refer specifically to feedback that they provided. Student may also respond to a question about the instructor’s collection and implementation of student feedback.
- **Instructor creates opportunities for student-instructor interactions**: Student discusses the instructor creating opportunities for student-instructor interactions, such as greeting students when they enter the classroom, approaching students to engage in small talk before class, talking to students as they complete group work during class, answering student questions after class, emailing students, encouraging students to attend office hours, or in general. Student may discuss witnessing these interactions, participating in them, or the instructor’s efforts to create them broadly. Student may also respond to a question specifically about the instructor’s attempts at creating opportunities for student-instructor interactions.

Perceptions:

- **Student perceives instructor is more human**: Student indicates that they perceive the instructor seems human, was humanized by something, or seemed more human because something occurred compared to if that thing had not occurred. Student may place this instructor’s “humanness” in contrast to other professors they have had, and they may describe that they perceived those other instructors as robotic, inhuman, or individuals who they viewed as only instructors rather than as whole people.
- **Student perceives instructor is the champion of students**: Student indicates that they perceive the instructor is a champion of students, meaning the instructor has their best interest in mind and genuinely wants them to succeed. Student may specifically say that the instructor is not intentionally tricky in the language of her questions or in her communication with students or may discuss feeling like this instructor, perhaps in contrast to some of their other instructors, is not out to get them. Student may also say that they perceive the instructor is truly rooting for students and wants them to do well, and she does everything she can to help them do so. Additionally, student may emphasize that the instructor prioritizes fairness by making sure all students have the same chance to succeed and that the instructor would not do something for one student that is not available to all students.
- **Student perceives the instructor cares**: Student indicates that they perceive the instructor cares. Student may discuss one or multiple of a variety of things that they perceive the instructor cares about, including but not limited to academic integrity, student wellbeing, student learning, her teaching responsibilities, or the course overall. Students may also discuss that they think the instructor cares more than other professors they've had. The word “care” should appear in a quote about the instructor for this code to count.
- **Student perceives instructor is approachable**: Student indicates that they perceive the instructor is approachable, including feeling personable and/or familiar to them. Student may explain that the instructor does not seem intimidating and may explain that this differs from how they typically view their instructors, or they may describe that the instructor seems truly available for them to talk to, whereas other instructors do not. If student extends their discussion to their motivation or tendency to seek help from the instructor, the sentiment would instead count under the effort behavior “Student wants to or does seek help from the instructor,” rather than this code.
- **Student perceives instructor is trustworthy**: Student indicates that they perceive the instructor is trustworthy. Student may specifically state that they trust the instructor as a person, that they trust her with their learning, or that they trust her intentions with various practices she implemented. Student must discuss ideas related to trustworthiness and/or credibility for this code to count.
- **Student perceives instructor recognizes students have other commitments outside of the course**: Student indicates that they perceive the instructor recognizes that this course is not students' whole life as they have other responsibilities, including the other courses or obligations in their personal lives. Student may discuss that the instructor recognizes they are busy and may indicate that this influences the instructor’s expectations of them or behavior towards them.
- **Student perceives instructor is relatable**: Student indicates that they perceive the instructor is relatable. Student may generally describe the instructor in this manner or may specifically discuss something that they share in common with her. Student may also describe that the instructor seems more on the students' level, rather than superior to them or “higher up” in some way.
- **Student perceives the class is warm, not isolating**: Student indicates that they perceive the course is a warm, welcoming, and inviting space, rather than a chilly, isolating, or competitive one where they are alone in their learning. Student may describe feeling personally supported by and/or supportive of others, rather than disconnected from others in the environment.
- **Student perceives the class is a community**: Student indicates that they perceive the course is a community or that something within the course helped strengthen the sense of community present within the course. Student may compare the class to a team, family, or a similar bonded unit, and they may explain that it feels like everyone is working together towards a joint goal.
- **Student perceives the class has an inclusive class culture**: Student indicates that they perceive there is an inclusive classroom culture in the course, where everyone is respected regardless of their identities, needs, and experiences. Student may explain feeling that they and/or their peers can be their true selves within the space, rather than leaving parts of who they are at the door.

Feelings:

- **Student feels like they matter in the course**: Student indicates they feel like they matter within the course. Students may use different language to describe this feeling, including but not limited to saying explicitly that they feel they matter or are important in class or to someone within it. Students may explain that they feel recognized as a real person in the course and do not feel like they are just a number or just a grade in the class, and they may specifically say that in large classes, they often feel like they are just a number or a grade to their instructor, but that in this course, they do not feel that way. Student may also say that they feel seen, heard, valued, or accepted within the course, including that someone would notice if they were absent from the class. They may specifically discuss feeling like they and/or their contributions are valued within the class or that they can change the trajectory of the class by attending and contributing their views.
- **Student feels more relaxed or less stressed**: Student indicates that they felt relaxed, not stressed, or not tense, either in the course in general or about some particular aspect of the course such as exams. Student may specifically say they felt more relaxed or less stressed than they usually do in their courses or than they would have if something else hadn't occurred.
- **Student feels temporarily negative emotions**: Student indicates that they felt short-term negative emotions at some point in the course, such as feeling bad, sad, guilty, or frustrated about something. To count under this code, student must express that the feeling was minor, short-lived, present in the moment, or ultimately overrun by a different, positive emotion.
- **Student cares about the course**: Student indicates that they care about the course. Student may specifically say that they care about the course and the content/information they are learning about or may express that they actually want to learn within the course.
- **Student feels comfortable talking to peers**: Student indicates that they felt comfortable talking to their peers in the course. Student may specifically describe feeling comfortable initiating conversations or engaging in discussions about the class or even about non-content topics. They may also specifically discuss that they feel more comfortable engaging with their peers in this course than in other classes, or that it does not feel weird or awkward to talk to each other, even if it usually would.
- **Student feels excited or passionate about the course**: Student indicates that they felt excited or passionate about some aspect of the course, such as particular topics they were learning about, specific practices the instructor implemented, or even the course as a whole.
- **Student feels happy or is in a positive mood during class**: Student indicates that they felt happy or were in an otherwise positive mood during class. Student may compare their feelings in this course to how they typically feel in their other courses, explaining that they feel much more positive within this course than they usually do, or they may explain that their mood changes in a positive way when they enter the class even if they were feeling negatively before attending.
- **Student feels less alone**: Student indicates that they feel less alone or do not feel alone in their experiences at all. Student may say they feel this way in the class in general or may explain that something that happened/happens in the class makes them feel less alone than they otherwise would have. To count under this code, student may specifically say the phrase "less alone" or may discuss recognizing that they are not the only person in the course who is experiencing or has experienced something.

Effort behaviors:

- **Student is more engaged or pays more attention in class**: Student indicates that they were more engaged or paid more attention during class or felt motivated to be more engaged or attentive, including to the content or to what the instructor had to say. Student may specifically compare their engagement or attention to how they feel in their other courses and explain that in their other courses, they are either less engaged or attentive than they are in this class or are not engaged or attentive at all.
- **Student wants to or does seek help from the instructor**: Student indicates that they wanted to ask the instructor for help more, felt more comfortable asking the instructor for help, or actually did seek help from the instructor. Student may specifically discuss that they were not scared of looking dumb to the instructor or were not afraid of making mistakes and saying something wrong when interacting with the instructor and asking her questions.
- **Student wants to or does try harder in the course**: Student indicates that they wanted to try harder or actually noticed themselves trying harder within the course. Student may specifically describe feeling that they put more effort into their work in the class or were more motivated to do better or even do their best within it.
- **Student wants to or does go to class more**: Student discusses that they want to go to or be in the class, that they look forward to attending, and/or that they actually attend more. Student may discuss that while they usually do not look forward to going to their classes, they get excited about going to this class or actually want to be there, rather than just feeling like they have to be there. Student may indicate that they attend class more often than they usually do or than they think they would in other circumstances.

**Supplemental File 5: Perceptions, feelings, & effort behavior quote tables**

**Table S1**: Description and an example quote fragment for each perception students described as resulting from one or more of the instructional practices.

| **Student perception** | **Perception description** | **Example quote fragment** |
| --- | --- | --- |
| Student perceives the instructor is more human* | Student perceives the instructor seems more human, meaning the student views the instructor as a real person with experiences and emotions rather than just an authority figure or a robot. | Student 31: “I think that really makes [the instructor], instead of just a scary professor, she's a human.” |
| Student perceives the instructor is the champion of students | Student perceives the instructor is a champion of students, meaning she actively advocates for students' success and works to improve the course for their benefit, always acting with students’ best interest in mind. | Student 44: “I think [the instructor] wants us to see us do good in life, and I think the way she sets up her lectures and this class in general is just her kind of showing us or helping us to reach our goals” |
| Student perceives the instructor cares* | Student perceives the instructor genuinely cares, including caring about students, student wellbeing, student learning, her teaching responsibilities, and the class overall. | Student 52: “I do feel that she cares. [...] She cares about your education, she cares about students understanding [the material]. [...] She cares about how we feel about the class.” |
| Student perceives the instructor is approachable | Student perceives that the course instructor is approachable, personable, familiar, and/or not intimidating. | Student 32: “It increases [the instructor’s] approachability. I could definitely just go up to her and ask her a question.” |
| Student perceives the instructor is trustworthy | Student perceives that the instructor is trustworthy or credible, as a person, instructor, and/or authority figure. | Student 20: “I trust her, if that makes sense… It builds trust in the sense that I can trust her to be a fair professor.” |
| Student perceives the instructor recognizes students have other commitments outside the course | Student perceives that the instructor understands that students have responsibilities beyond the class, such as work or personal challenges, that could impact their performance or capabilities within her course. | Student 5: “I feel like she's more understanding as well, because… she understands that we have all these other things going on in our life.” |
| Student perceives the instructor is relatable | Student perceives that the instructor is relatable to themselves, potentially because they have had shared experiences or hold similar perspectives on a topic. | Student 16: “It makes it just feel like I can relate more to my professor.” |
| Student perceives the class feels warm and not isolating* | Student perceives that the class feels warm and welcoming, rather than isolating, explaining that they feel supported and supportive in the classroom rather than disconnected or in constant competition. | Student 48: “I think that students in general feel more comfortable and connected [in this class]. [There’s not a] sense of competition.” |
| Student perceives the class is a community | Student perceives that the course feels like a community, explaining that the class environment encourages collaboration and teamwork among students or describing the class as a cohesive unit. | Student 33: “We're really in community with each other instead of just individuals listening to someone talk. It feels a little more intimate even though I've had lectures in that same room, it feels different than those.” |
| Student perceives the class has an inclusive culture* | Student perceives that the classroom has an inclusive culture that is respectful of all individuals, including those with diverse identities, needs, and experiences, and that all students can be their true selves within the space. | Student 34: “[The instructor] has really tried to make sure that we are coming as who we are. We're not leaving our emotions at the door. We're able to bring in any thought, any feelings into the room.” |

*Perception specifically asked about in our interview protocol

**Table S2**: Description and an example quote fragment for each feeling students described as resulting from one or more of the instructional practices.

| **Student feeling** | **Feeling description** | **Example quote fragment** |
| --- | --- | --- |
| Student feels like they matter in the course | Student feels that they matter in the course, explaining that they feel seen, heard, recognized, valued, or like they are more than just a number or one of many in the large class. Student may explain that the instructor would notice if they were absent from class or that they feel they can change the trajectory of the class through attending and contributing. | Student 36: “It makes you feel like you're heard, your concerns aren't for nothing.” |
| Student feels more relaxed or less stressed | Student experiences reduced stress and pressure related to the course. They feel calmer or more relaxed in the course or in general. | Student 24: “It makes the [course] environment less stressful. It lets me know that I can be more relaxed in the environment.” |
| Student temporarily feels a negative emotion | Student feels a short-term negative emotion during class, such as sadness, guilt, discomfort, or frustration, but the feeling was temporary or resolved over time. | Student 18: “In the beginning I was kind of annoyed about it… But honestly, her method of teaching has helped me kind of fall back in love with learning.” |
| Student cares about the course | Student feels that they develop a stronger emotional investment in the course and its content. Student feels that they care about the course and their learning and success within it. | Student 47: “It makes me care about the class more.” |
| Student feels more comfortable talking to peers | Student feels safe and confident interacting with classmates. They feel comfortable asking questions, discussing ideas, or working with peers without fear of judgment. | Student 22: “You feel really good talking to each other and explaining if you're wrong, how you're wrong, and you're just comfortable in that sense and there's no judgment.” |
| Student feels excited or passionate about the course | Student feels emotions such as enthusiasm, interest, or excitement when learning about the course material or feels excited or passionate about the course overall. | Student 51: ”[It] makes me more excited about the course.” |
| Student feels happy or is in a positive mood during class | Student feels happy or in a positive mood in general while they are in class, attending lecture, and/or participating in course activities. | Student 22: “It starts me off in a positive mood once I get into class, even if I was in a bad mood before.” |
| Student feels less alone | Student feels less alone in their life experiences, explaining that they realized that other classmates share similar experiences to the ones they have had, which made them feel like there was a shared experience among students in the class. | Student 9: “I was like, okay, I'm not the only one who is struggling with all these things. [...] There are a lot more people going through similar experiences than I think.” |

**Table S3**: Description and an example quote fragment for each effort behavior students described as resulting from one or more of the instructional practices.

| **Student effort behavior** | **Effort behavior description** | **Example quote fragment** |
| --- | --- | --- |
| Student is more engaged or pays more attention in class | Student wants to or does become more engaged, focused, and attentive during class or class activities. | Student 33: “I feel like that encourages me to really engage with the material instead of just regurgitating information.” |
| Student wants to or does seek help from the instructor | Student is comfortable reaching out to the instructor for academic support or clarification, explaining that they would not be nervous seeking help from the instructor, that they actually did seek help from the instructor, or that they are more likely to seek help from the instructor than they were previously or would have been otherwise. | Student 28: “[It makes me] more inclined to ask her questions.” |
| Student wants to or does try harder in the course | Student is motivated to or does try harder when completing course activities or wants to try harder, be better, and/or do the best they can in the class overall. | Student 23: “100%, it makes me want to try harder. [...] It makes me want to do my best when it comes to out of lecture assignments, all that kind of stuff.” |
| Student wants to or does go to class more | Student is motivated to attend class regularly or feels that they actually attend class more than they were previously or would have otherwise. | Student 3: “I feel really motivated to go to lectures. [...] It makes me a lot more excited to come to class and learn.” |

**Supplemental File 6: Cause-effect quote tables**

**Table S4**: Cause-effect pairs described by students in our study in which an instructor practice was discussed as the cause of something else. Cells shaded in orange are instructor practices, cells shaded in blue are student perceptions, cells shaded in yellow are student feelings, and cells shaded in green are student effort behaviors.

| **Cause** | **Effect** | **Example quote** |
| --- | --- | --- |
| Instructor uses student names | Student perceives the instructor is more human | Student 50: “[The instructor] saying [students’] names… she's acting like a human. And then other professors are just teaching, I guess.” |
|  | Student perceives the instructor cares | Student 23: “[The instructor is] going an extra step to make sure she identifies you and remembers you, so you feel that she cares more about this question that you're about to ask and this conversation you're about to have, rather than just ‘Let me answer these questions and get these kids out of here so I can go back to my office.’” |
|  | Student perceives the instructor is approachable | Student 32: “[The instructor] did call me by my name because of the name tag. And I think that's a positive thing […] It increases her approachability.” |
|  | Student perceives the instructor is relatable | Student 51: “Talking to [the instructor] when she addresses you by name, it feels less like you're talking to someone who knows a lot more than you. [It] makes it feel like you're talking to maybe another student or just someone who doesn't have so much power and knowledge over you, [unlike] how it typically feels when you're talking to a professor. So her calling us by name just makes it feel more relatable.” |
|  | Student perceives the class is a community | Student 24: “[The instructor using student names] had a positive impact because it makes you feel more like you're in a community.” |
| Instructor uses student names | Student feels like they matter in the course | Student 9: “When they [the instructor and TAs] use my name, honestly, I feel nice. When they're like, okay, [Student 9], let me check on that for you. I'm like, whoa, they remember my name. I am important enough that they would recognize me. It’s not just like, oh, I'm putting in all this effort into a class for no reason. It's like they recognize that I am a student in their class, not just again, another ID number or not just another passerby.” |
|  | Student temporarily feels negative emotions | Student 7: “Within the first two or three weeks of when class started, [the instructor used my name for the first time]. And at first it was a little nerve wracking, because I'm not really used to a professor just knowing who I am. I usually just come to lecture and take notes and then just leave. At first I was nervous, and then over time now I kind of look forward to our little chats.” |
|  | Student feels comfortable talking to peers | Student 22: “We would write our names on these pieces of paper and then fold them and they'd be out. And it really helped to be able to reach out to people at the beginning of the course when you felt shy to talk to them.” |
| Instructor uses student names | Student is more engaged or pays more attention in class | Student 7: “I think that just the fact that the professor knows your name or just notes your name in such a large class, […] it makes you want to pay more attention to what's going on in class. […].” |
|  | Student wants to or does seek help from the instructor | Student 9: “Because I know that she recognizes me [since she used my name], I feel more comfortable asking a question that I would previously think is stupid.” |
|  | Student wants to or does try harder in the course | Student 15: “If your professor knows who you are, you start to care a lot more if they see you off task or performing good or bad on exams. So I think there's more motivation along with feeling like your professor knows your name because you want to create a good impression for them.” |
| Instructor gets to know the class as a whole | Student perceives the instructor cares | Student 5: “When [the instructor] shared the [demographic survey] results, I think it… shows that she cares.” |
|  | Student perceives the instructor is approachable | Student 49: “Because [the instructor] is reaching out to us and wanting to learn what we are as students through that survey that she did in the beginning… students will just see [her as] being more friendly, and it made it easier to talk to her.” |
|  | Student perceives the instructor recognizes students have commitments outside the course | Student 37: “I feel like [the demographic survey] showed that she's a little bit more understanding than some other instructors. It asked questions about what languages we grew up speaking in the house, what our financial status is. And I just feel like that's important to understand as a college student since it is difficult to be juggling things and work and stuff like that. I feel like that just shows that she's really understanding [of that].” |
|  | Student perceives the class feels warm and not isolating | Student 15: “I think that when you come into the classroom understanding that there might be people from all different backgrounds, it makes you more empathetic towards them. And going forward, it feels like a less competitive environment. I think pre-med is a very competitive field, [but] I don't feel competitive in this class, I just feel like I wish success on my peers.” |
|  | Student perceives the class is a community | Student 34: “Because it is such a big class, being able to understand who we are as a whole [...] just helps the community and helps us get to know each other.” |
|  | Student perceives the class has an inclusive culture | Student 19: “[Seeing the demographic survey results] helps me think about how my behavior towards [my peers] could impact them or what I say to them could impact them, and just creates a general idea of what people could be going through. So you could always maintain a respectful attitude and dialogue.” |
| Instructor gets to know the class as a whole | Student feels like they matter in the course | Student 31: “After taking [the survey about my identities], I felt great, but then I felt seen and heard after she actually presented the results of that [survey during class].” |
|  | Student feels comfortable talking to peers | Student 25: “It's cool to see those connections [from the demographic survey results] because that gives you something to start asking people, just to try to find those people. And it helps when we're having [in-class] discussions, and maybe my friend who's always there with me is not there that day, it makes it easier for me to want to try and connect to other people. Because it's like, okay, the majority of the class wants to go pre-med. I could always have something to talk about just to get those conversations going, and it makes it easier for me to narrow down potential topics to talk about.” |
|  | Student feels less alone | Student 36: “I remember seeing those stats [from the demographic survey …] it just made me feel, and this is going to sound corny, not as alone, like, ‘Oh, there's other students who are similar to me and we're all taking the same class together and going through the same maybe similar situations.’” |
| Instructor shares information about herself in class | Student perceives the instructor is more human | Student 6: “[The instructor] being open about her life, her sexuality or her mental health issues, I think it makes her more human.” |
|  | Student perceives the instructor cares | Student 27: “When [instructors] share these stories, [I feel like] they do care about us. And what I mean by us is, the students… Sure, they might be interested in their research, but I feel like they're willing to take students underneath their wing and to show that they care.” |
|  | Student perceives the instructor is approachable | Student 24: “[The instructor sharing had] a positive impact because I got to know her more. So if I did want to talk to her about a subject, then I'd just feel more comfortable knowing who I'm talking to.” |
|  | Student perceives the instructor is trustworthy | Student 15: “The instructor] comes from a very well-educated background, and so knowing that information establishes credibility with her… She has demonstrated that she's spent a lot of time doing research in this field, she has gone to accredited universities.” |
|  | Student perceives the instructor is relatable | Student 36: “I don't have dogs, but I dog sit quite a bit and I love dogs, and I think it's silly when she shows her dog. And then I also like when... I know she hikes a lot and I think that's cool because I also love to hike. So with little things like that, I'm like, ‘Oh, we relate on a level outside of academics.’” |
|  | Student perceives the class feels warm and not isolating | Student 34: “By connecting [the class content] to herself and being vulnerable [about who she is], it's just so much more comforting to go into that space.” |
|  | Student perceives the class is a community | Student 51: “It's a good thing that she says personal information like that because it does make people feel more part of a community.” |
| Instructor shares information about herself in class | Student feels more relaxed or less stressed | Student 53: “I [also have a dog], and it was really cool to kind of bond with [the instructor] in that way and then also hear about some of the research that she's done… It brings down those nerves on the first day of class.” |
|  | Student feels excited or passionate about the course | Student 7: “Most of the time when you're choosing your class professor, we usually just look at Rate My Professor to see their rating. But once you actually are in the class and you see the professor, when she mentions stories about herself or just information in general, [...] it helps me stay excited to learn. Just because I'm not hearing some random professor talking about what they're paid to teach about.” |
| Instructor shares information about herself in class | Student is more engaged or pays more attention in class | Student 15: “Knowing that someone with higher authority like [my professor] is comfortable sharing something so deep and personal makes me want to engage even more because we have something like that in common.” |
|  | Student wants to or does seek help from the instructor | Student 43: “Knowing just a little bit about the professor definitely helps me feel more comfortable asking questions in class or going up afterwards and talking to her.” |
|  | Student wants to or does go to class more | Student 4: “[The instructor sharing information about herself] just builds that rapport between the student and the professor. I want to show up to class and add onto [my] knowledge of the professor over the semester.” |
| Instructor normalizes and fosters student mental health | Student perceives the instructor is more human | Student 8: “[The instructor] shared her personal experience with mental health, and it kind of made you realize like, ‘Oh, these professors are also people and not just this random robot talking to me and teaching me stuff.’” |
|  | Student perceives the instructor is a champion of students | Student 3: “[The instructor] implementing content related to stress and how that impacts academic performance [...], all that kind of stuff, it just goes to show that she's very invested in what she's teaching us, and she's very invested in the process of our learning just as much as she is in the actual content.” |
|  | Student perceives the instructor cares | Student 11: “It makes it feel like she cares, her being like, ‘Go practice mindfulness, it's an assignment, but it's good for you, go do it.’” |
|  | Student perceives the instructor is relatable | Student 37: I also struggle with some mental health… So I just think knowing that [the instructor struggles with depression],... It makes me feel like she's just a person just like we are.” |
| Instructor normalizes and fosters student mental health | Student feels like they matter in the course | Student 4: “She just does a lot of affirmations with us about how hard we've worked, and that's really encouraging as well. I think it's just another way to feel like you're not just one fish in a big pond. In a huge lecture, it just feels like your efforts are actually being recognized.” |
|  | Student feels more relaxed or less stressed | Student 47: “[After the first exam, the instructor] taught us mindfulness activities and I actually started implementing them in my day-to-day life. And before the next exam, she was like, ‘We'll come in, there's going to be bird sounds playing,’ and 30 minutes before I came in [for the exam], I meditated and implemented what she said about regulating parasympathetic or sympathetic nervous systems. [...] I was so much calmer.” |
|  | Student feels less alone | Student 22: “[The instructor normalizing mental health] is the best part of the class overall, especially with how many people suffer from mental health issues these days. Like me personally, I've always had a ADHD and autism and anxiety, so to be recognized and learn off these things I've struggled my whole life with—it 100% helps me learn the course material and know that I'm not alone in this situation.” |
| Instructor normalizes and fosters student mental health | Student is more engaged or pays more attention in class | Student 7: “Talking about mental health and how it's important for those that need it will help build that first step with keeping students captivated in class.” |
|  | Student wants to or does go to class more | Student 9: “I've been struggling with mental health since I was seven. Having an educator recognize it in such a broad scale, it was appalling in a way that it's just never happened to me in my life. [...] As someone who struggles with these things, I feel more motivated to go to class to try hard to do things. I just feel more willing to push through. [...] I have still never missed a class beyond one that I literally had no choice but to miss for a career opportunity. I think that does speak volumes in itself.” |
| Instructor collects and implements student feedback | Student perceives the instructor is more human | Student 6: “[The instructor] implementing feedback right away […] makes her human.” |
|  | Student perceives the instructor is a champion of students | Student 4: “[The instructor has] always told us that she's open to ideas, and her goal in this class is to make it the best for us and our learning styles. [...] A lot of professors are really set in their ways, and they like what they do and how they teach, but [this instructor is] always like, ‘If there's a way that I could be doing it differently, that's better for you guys,’ she's so open to it.” |
|  | Student perceives the instructor cares | Student 21: “[This instructor is] the only one that I've experienced where she wants to gauge the class. And I do appreciate that. Because… each class is going to be different. So, the fact that she does that,... I think it shows that the teacher really cares.” |
| Instructor collects and implements student feedback | Student feels like they matter in the course | Student 2: “The surveys [make] a student feel wanted by [showing], ‘Hey, I want your feedback on this. How does this make you feel?’... Those surveys make us feel like we are being heard.” |
|  | Student feels more relaxed or less stressed | Student 53: “[The instructor asking for our feedback] made me feel a little bit more at ease with the course. Because you just know, if something went wrong, you know you were going to be asked about it, and then she was going to fix it.” |
|  | Student temporarily feels negative emotions | Student 1: “[The instructor changed] her lecture style a little from what she was immediately comfortable with. And I think for a little bit there, the lectures were a little disjointed because it felt like she was trying to tweak things as she was going, to try and cater to as many people as possible.” |
| Instructor collects and implements student feedback | Student is more engaged or pays more attention in class | Student 9: “She's the first professor I've had where she's actively taking initiative to get feedback from us and improve the class for us. She's basically just doing it for us for our benefit… so we can be more involved, more engaged.” |
|  | Student wants to or does seek help from the instructor | Student 29: “They have a Google form, where [the instructor] answers questions 24/7, so that makes people feel even more comfortable asking questions, because then they don't have to raise their hand in a big lecture hall.” |
| Instructor creates opportunities for student-instructor interactions | Student perceives the instructor is more human | Student 38: “Seeing [the instructor] walk around at the beginning of class and talking to students before class starts, that also makes her seem more human.” |
|  | Student perceives the instructor is a champion of students | Student 1: “I feel like [the instructor facilitating personal interactions] definitely shows an initiative of her wanting to go out of her way to make sure that people are on track and doing well in her class, which I don't think I've ever seen a professor do with that many students.” |
|  | Student perceives the instructor cares | Student 3: ”[The instructor] comes up and does talk specifically to students. So, we have that vibe that she actually cares about us.” |
|  | Student perceives the instructor is approachable | Student 3: “I think [the instructor has] done a great job in being the one to initiate these conversations [with students] so that we know she's available to talk to.” |
|  | Student perceives the instructor is trustworthy | Student 14: “Having a simple conversation with her before beginning class,... I'm like, "Oh, okay. I feel somewhat of a connection with this person. I can in some way trust them with what they're teaching me." |
|  | Student perceives the class feels warm and not isolating | Student 19: “[The instructor] or one of the TAs standing at the door greeting you, I think that creates more of an inviting aspect to [the class].” |
|  | Student perceives the class is a community | Student 22: “More on the greetings and the personalized emails, that helps build a sense of community really as it feels like [you know] each other and you're friends overall. […] The professor just talking to students before and during class is the most basic step that improves the greatest sense of community.” |
| Instructor creates opportunities for student-instructor interactions | Student feels like they matter in the course | Student 34: “[The instructor] will walk around in the beginning, [and] chat with people here and there... Having a professor ask you how your day is going or something that you guys talked about last week,... that shows that they want to learn about you… [It] makes you just feel like more of a person and less of a student.” |
|  | Student feels more relaxed or less stressed | Student 24: “I do know [the instructor] tries to start conversations [with students]… I feel like it definitely makes me less stressed.” |
|  | Student cares about the course | Student 19: “[When] someone says hello and you say hi back and you have a smile on your face. I don't know, it just makes you want to go into [the class] wanting to learn instead of being against it.” |
|  | Student feels comfortable talking to peers | Student 10: “I think it makes it easier to talk to students around you, especially if [the instructor] comes up while you're having group discussions,... I guess it makes it easier to open up and start talking in the first place.” |
|  | Student feels excited or passionate about the course | Student 7: “With [the instructor] walking around [to talk to students … ], it made me get interested in what she was teaching and then think about how, "Oh, so this is why this happens.” |
|  | Student feels happy or in a positive mood during class | Student 14: “I feel like for me, it's made me a happier person knowing that I have a professor [who] is willing to have a conversation with me, even if it's just a, "Hey how are you? What'd you do this weekend?" It just betters up my mood, especially as an introvert, having someone do that first step, not having to do the effort all the time.” |
| Instructor creates opportunities for student-instructor interactions | Student is more engaged or pays more attention in class | Student 14: “[The instructor] comes around, talks to everybody, asks them what they did for the weekend. And I think for me, [...] it just opens a new brain path that actually gets me to focus on her lecture.” |
|  | Student wants to or does seek help from the instructor | Student 34: “Even if [the instructor is] not talking to me and I just see them talking to another student down the row, that makes me feel comfortable being like, ‘I do feel comfortable to go into their office hours,’ because it can be really scary to go into a TA or professor's office hours.” |
|  | Student wants to or does try harder in the course | Student 23: “I love seeing [the instructor] greet students. [...] I think that [in other classes] we typically receive a greeting as a class as a whole in the beginning. ‘Hi. Everyone.’ And then it's usually just like, ‘Today, we're going to be talking about this.’ Go. So, I definitely think [the personal greetings are] something that [this instructor] does that I don't typically experience in other classes.”  Interviewer: “Are there any other impacts that you've noticed specifically on your experiences in [this course] because of these personal interactions?”  Student 23: “I really do feel inclined to work hard and to do my best to make [the instructor] proud.” |
|  | Student wants to or does go to class more | Student 3: “I think [the instructor] walking around the lecture hall before class and just randomly talking to students, that's been super effective. [...] Her taking the time to talk to us, whether it's about school or about something random, [...] it makes me want to come to class a lot more.” |

**Table S5**: Cause-effect pairs described by students in our study in which a student perception was discussed as the cause of something else. Cells shaded in blue are student perceptions, cells shaded in yellow are student feelings, and cells shaded in green are student effort behaviors.

| **Cause** | **Effect** | **Example quote** |
| --- | --- | --- |
| Student perceives the instructor is more human | Student perceives the instructor is approachable | Student 38: “[The instructor] seems more human. [...] she's not just this figure. She's a person, [... which makes her] more approachable.” |
| Student perceives the instructor is more human | Student wants to or does seek help from the instructor | Student 22: “When [my professors] seem more human, [...] it makes me less scared to ask questions to them and seek answers from them.” |
|  | Student is more engaged or pays more attention in class | Student 28: “[We] see her as a person, and not just someone lecturing to us… I would say it helps me be more engaged with the class.” |
|  | Student wants to or does try harder in the course | Student 23: “We see [the instructor] as more of a human. […] It just makes me want to try hard for her. It makes me want to succeed for her and reciprocate her effort.” |
| Student perceives the instructor is a champion of students | Student perceives the instructor cares | Student 23: “She always looks at the stats of everything. That really shows that she cares. [...] She's there to help us succeed in terms of learning test taking strategies, in terms of managing our stress and all that kind of stuff, which is definitely above and beyond what a regular professor would do.” |
| Student perceives the instructor is a champion of students | Student wants to or does try harder in the course | Student 29: “[It] me want to learn more and that makes me want to do better, because [the instructor] wants me to do well. Since she wants us to do well, it makes me feel more motivated.” |
| Student perceives the instructor cares | Student perceives the instructor is more human | Student 27: “I feel like it makes [the instructor] seem more human to me, because she does care about us and wants to know how she can make herself be better and how to make her classes better.” |
|  | Student perceives the instructor is a champion of students | Student 37: “If you know your professor cares, they're purposely designing the class in a way where they want people to succeed.” |
|  | Student perceives the instructor is approachable | Student 45: “The way she talks about certain things, she seems like she cares enough to where if you're going to ask a question, you're going to be met with pretty positive and good feedback. I think she could answer your question very well, and she would just be happy that you're asking a question at all. She just seems pretty approachable.” |
| Student perceives the instructor cares | Student feels like they matter in the course | Student 48: “In general, it's just nice to know that someone else cares about you. And so, especially when it's your professor, who in the past maybe other professors have not seemed like they cared, it’s nice and it's different. You feel more seen in the course.” |
|  | Student feels more relaxed or less stressed | Student 10: “I think it's comforting to know that [the instructor] cares [about student success...] because I'm not super stressed about my grade.” |
|  | Student cares about the course | Student 3: “If the professor shows that they care about their students, then it makes me innately want to care a little bit more, [too].” |
| Student perceives the instructor cares | Student is more engaged or pays more attention in class | Student 38: “I feel like I'm less distracted. I'm more engaged in what they're saying because if they care about me, then I care about what they have to say more.” |
|  | Student wants to or does seek help from the instructor | Student 19: “I've had teachers, you ask them a question and you get ‘Come to my office hours’ or ‘Let me get back to you on that.’ They just brush you off, and [this instructor] really seems to care that her students have questions, which is a big thing. [It] makes you comfortable and you might actually reach out to her at other points to ask other questions and further develop your learning.” |
|  | Student wants to or does try harder in the course | Student 44: “I think it just shows me that they care. I've never really needed to have a personal connection with my professor, but just the fact that they care showed me that I also want to put my effort into this class as well.” |
|  | Student wants to or does go to class more | Student 18: “Having a professor who actually deeply cared was impactful...It made me just rethink how I felt about coming to lectures. I live off campus, so I don't really like coming on campus, but it made me realize the importance of coming to in-person lectures and actually being there and being able to interact with people.” |
| Student perceives the instructor is approachable | Student perceives the instructor cares | Student 30: “She shows us that she is approachable and that we should ask questions and come to office hours and stuff like that. That definitely does show that she cares.” |
| Student perceives the instructor is approachable | Student wants to or does seek help from the instructor | Student 12: “I want [my instructors] to be open and approachable, and I think [this instructor] does a good job about that. [...]. So, if I did need help in the class, I'd feel more comfortable going up and asking for help.” |
| Student perceives the instructor recognizes students have other commitments outside of the course | Student perceives the instructor cares | Student 32: “I think [the instructor] cares the most about us using the time in class to learn. That 50 minutes that we have in class, she wants us to use almost 50 minutes learning, to get the most out of that class. I think because she also cares about us as college students, we have so much on our plate, she wants us to learn while we're there so we don't have to do much outside of class.” |
| Student perceives the instructor recognizes students have other commitments outside of the course | Student perceives the instructor is approachable | Student 29: “[The instructor] understands that we have other responsibilities outside of classes, and I feel like the way that she sees that and addresses that is personable, and she makes us feel like it's okay to have other things going on.” |
| Student perceives the instructor recognizes students have other commitments outside of the course | Student feels more relaxed or less stressed | Student 14: “I think it just gave me a little bit of room to breathe. It's a chip off my shoulder. I don't have to be so stressed out just in case something happens that I can't control. I know that this professor and this TA team is more than willing to help out, because they understand that life happens and not a lot of professors get that.” |
| Student perceives the class feels warm and not isolating | Student feels more relaxed or less stressed | Student 53: “It makes the class just less stressful. I don't really feel like I have to care about how other students are doing in this course, [...] but in other courses, there's talks of like, ‘I don't understand this, but this person does,’ and, ‘How's your understanding of it different from mine?"’ and it's just very catty. It's just very competitive, and I don't really feel that in [this course].” |
| Student perceives the class feels warm and not isolating | Student wants to or does go to class more | Student 19: “There's people talking, people laughing and smiling and it makes it more of a place that you'd want to be than a place that you're forced to be.” |
| Student perceives the class is a community | Student feels comfortable talking to peers | Student 53: “A lot of the time, I don't really talk to people in other classes, but this one created that safe environment where I felt safe to make friends and talk to the people next to me. [We] understand that we are all going through these science courses together and kind of depend on each other.” |
| Student perceives the class is a community | Student wants to or does go to class more | Student 34: “I just love the class and I like what [the instructor is] doing with trying to build a community. It just makes it more fun to go into class and makes me actually want to be there rather than some classes when it's just us being talked at for 50 minutes.” |

**Table S6**: Cause-effect pairs described by students in our study in which a student feeling was discussed as the cause of something else. Cells shaded in blue are student perceptions, cells shaded in yellow are student feelings, and cells shaded in green are student effort behaviors.

| **Cause** | **Effect** | **Example quote** |
| --- | --- | --- |
| Student feels like they matter in the course | Student cares about the course | Student 52: “You just feel less of a number. You just feel like somebody actually cared/noticed if you came to class that day.”  Interviewer: “And what are the impacts of feeling less like a number?”  Student 52: “It just overall makes you [...] care about the class more. It helps you stay invested.” |
|  | Student wants to or does try harder in the course | Student 37: “I just feel like that is the extra motivation that I need to actually contribute to the course, since I know I'm not just getting lost in the shuffle. [...] I feel like I'm more seen and I'm just not lost in the class. It holds me more accountable to continue doing well in the course.” |
|  | Student wants to or does go to class more | Student 36: “It all kind of just comes back to just not being just another student in a lecture hall. You feel like showing up to class matters [...], just being there. I feel like that's a lot of what this draws back to is wanting to be there and enjoying being there.” |
| Student feels comfortable talking to peers | Student perceives the class is a community | Student 7: “Definitely being able to talk to your peers around you [...] makes everyone feel like one team, instead of just a single student.” |
